# Sensitivity of enhancer characterization depends on promoter usage *in cellulo* and *in vivo*

**DOI:** 10.64898/2026.12.02.770724

**Authors:** Din Selmanovic, Ozair Habib, Joseph D. Dougherty

## Abstract

Massively parallel reporter assays (MPRAs) enable characterization of noncoding regulatory elements, yet the determinants of assay sensitivity remain poorly understood. Further, the assays have seen limited implementation in cellularly complex tissues, like the living brain, and have shown challenges achieving reproducible signals. Therefore, we systematically evaluated promoter–element interactions using Inferred Stability Optimized MPRA (ISOMPRA) both *in cellulo* and *in vivo*: We characterized enhancer elements overlapping mutations from individuals with autism, each coupled to several promoters, when delivered to cell lines or developing mouse cortex. Promoter choice strongly influenced reproducibility, dynamic range, and thus statistical power to detect enhancer, repressor, and allelic effects. Stronger promoters improved signal-to-noise, cross-context consistency, and detection of repressors, while weaker promoters amplified effect sizes but increased variability. *In vivo*, promoter choice further dictated cell-type specificity and assay consistency. Strong promoters dramatically improve sensitivity, with further improvements by assessing both pre- and post-spliced RNA. These results inform future interrogation of noncoding effects in complex tissues *in vivo,* and propose necessary sample sizes needed for statistical power with MPRAs.

## INTRODUCTION

Understanding how cis-regulatory elements such as promoters, repressors, and enhancers shape gene expression remains central to decoding the functional impact of non-coding genetic variation. While genome-wide association studies have implicated thousands of variants within non-coding regions^1^, establishing causal mechanisms demands experimental frameworks that can quantitatively dissect how such variants influence transcription and RNA fate. For example, whole genome sequencing identified thousands of non-coding variants from individuals with autism^2^,which can be prioritized by machine learning algorithms as potentially functional,^3^ yet it remains essential to measure which indeed do alter gene expression and thus could be causal. Massively parallel reporter assays (MPRAs) enable simultaneous assessment of thousands of REs in parallel.^4^ However, MPRAs face fundamental challenges when extended to complex biological contexts (e.g., *in vivo*)^5^.

In addition, classic MPRA designs (e.g, STARR-seq, PTREseq)^6,7^ infer regulatory activity from steady-state RNA abundance. However, steady-state RNA reflects both transcriptional output and RNA stability, and candidate REs in MPRAs are often embedded in the 3′ untranslated region (3′ UTR), where they may simultaneously function as transcriptional enhancers and post-transcriptional regulators.^8^ Adding to this complexity, *in vivo* implementations of MPRAs introduce unique obstacles: viral delivery limits the number of transduced cells, and varied cell types are heterogeneous in their usage of each RE, leading to challenges with reproducibility, and thus sensitivity^5,9^. When studying disease-associated variants, it is essential to understand their consequences in the regulatory milieu relevant to the disease. Neurons, for example, express numerous transcription factors that are not expressed in neuroblastoma cell lines^10^.

To address two of these limitations, we previously developed the *Inferred Stability Optimised Massively Parallel Reporter Assay* (ISOMPRA): a framework which separately quantifies nascent (pre-spliced) and mature (post-spliced) RNA to infer transcriptional and post-transcriptional effects in parallel^8^ and adapted it to *in vivo*. ISOMPRA reduced false positives and false negatives for two benchmark libraries - one of candidate transcriptional enhancers and one of candidate post-transcriptional REs (UTR fragments). Yet reproducibility *in vivo*, especially for the enhancer library, which was coupled to a minimal promoter, remained marginal and thus required high sample sizes to detect allelic effects.

This highlighted that a key determinant of MPRA performance, yet one that is understudied, is promoter selection^11^. We hypothesize that promoter selection will fundamentally influence the dynamic range, baseline expression, and signal-to-noise of reporter constructs. In typical MPRA applications^12,13^, minimal promoters are frequently used to emphasise sensitivity for enhancer effects^14–16^; however, it is possible that their low basal activity would limit the detection of weaker elements or subtle variant effects. Conversely, stronger promoters increase transcript yield and improve recovery of barcodes but are hypothesized to compress enhancer-driven fold changes or obscure small regulatory perturbations^17,18^. However, this trade-off has not been examined in the brain.

Enhancers with cell-type-restricted activity in brain have been identified by coupling AAV-delivered element libraries to single-nucleus RNA-seq^19–21^ and by direct *in vivo* MPRA screens in mouse cerebral cortex^9,22,23^ and early postnatal forebrain^24^. Yet, the largest surveys of allelic effects at brain enhancers remain *in cellulo*, in primary human cortical cells and organoids^10^ or induced neurons^25,26^. Across these designs, and in transgenic assays as well^26,27^, the candidate element is almost invariably placed upstream of a minimal promoter, a convention inherited from *in cellulo* work and rarely revisited. *In vivo*, where the number of transduced cells is limited by viral spread, this choice places a low ceiling on the reporter transcripts recovered per element, and therefore on the precision of each measurement. Variance then becomes a limiting factor for allelic comparisons in particular, since the difference driven by single bases changes in a single regulatory element is typically far smaller than the difference between distinct regulatory elements^16^. So far, only a few papers have looked at allelic effects *in vivo*^9,24,27^, suggesting that challenges with sensitivity or reproducibility may be restricting experimentation. Furthermore, while power has been characterised for *in cellulo* MPRA analyses^28^, no equivalent estimates exist for *in vivo* designs. Therefore, we hypothesized that stronger promoters may improve reproducibility *in vivo*.

Beyond global effects on sensitivity, it is also unclear to what extent specific promoters interact with specific enhancers to alter activity^29,30^: an essential question as in the genome each gene uses a unique promoter sequence. Likewise, even predicted ubiquitous promoters may express differently across cell types (especially *in vivo)*^31,32^, and how this alters the ability to detect regulatory element function is unknown. Finally, ISOMPRA requires prepping two RNAseq libraries from each RNA sample: one from pre-spliced RNA which provides a direct measure of transcription, but is low abundance (and thus tends to have high variance), and one from post-spliced RNA, which is more abundant, but reflects both transcription and stability. Thus, when measuring transcriptional enhancers, it is unclear whether pre-spliced libraries alone are sufficient, or whether also quantifying the more abundant post-spliced RNA (even though this requires computational correction for stability effects) further improves sensitivity for detecting transcriptional effects.

Therefore, we employed ISOMPRA to systematically compare an enhancer MPRA driven by a number of different promoters of varying strength across two cell lines and in the mouse cortex. We observed that stronger promoters produced higher absolute expression, and can dramatically improve MPRA reproducibility and thus sensitivity for allelic effects *in vivo.* We also identified some examples where the effects of specific enhancers and their variants depended on the specific promoter. Further, we determined that sensitivity and promoter-enhancer interactions also depend on cell type. Finally, although ISOMPRA can most directly measure transcription by assessing just the pre-spliced RNA levels, also quantifying from the more abundant post-spliced RNA enhanced sensitivity for transcriptional effects, while still allowing detection of post-transcriptional effects as needed. Together, these findings highlight promoter selection as a key factor shaping outcomes of MPRAs, particularly in the brain.

## RESULTS

### ISOMPRA Design and Experimental Workflow

To systematically evaluate how promoter strength influences regulatory element activity, we constructed a panel of eight ISOMPRA plasmids differing only in promoter choice (**Figure 1A**) from presumed minimal (minP, miniCMV), moderate (SCP1, SV40, hsp68), and strong/constitutive promoters (midCMV, CMV, PGK).

**Figure 1:**
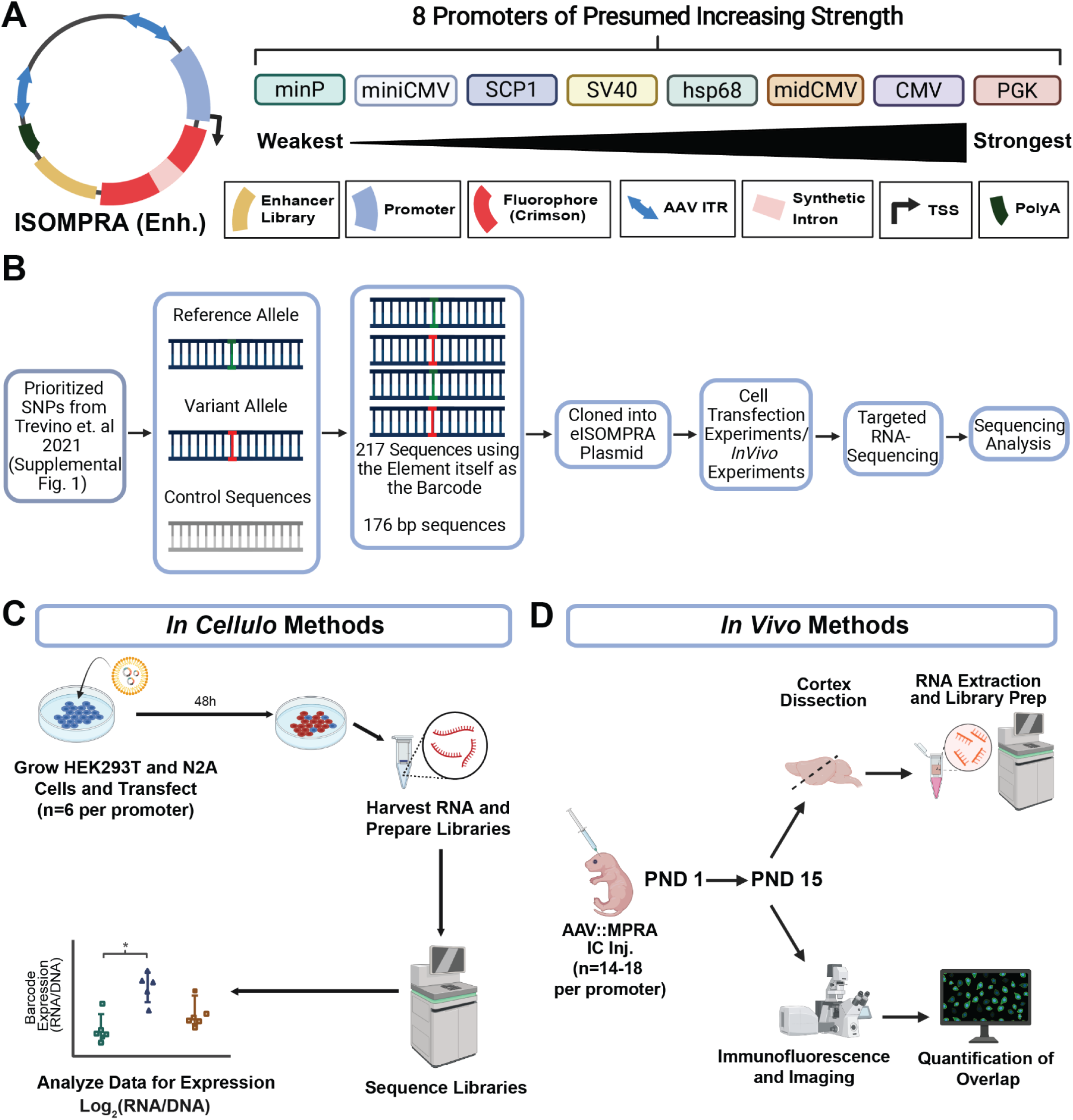
Overview of ISOMPRA assay design and experimental workflow. **(A)** Schematic of ISOMPRA reporter constructs. Each encodes a fluorophore with an intron and AAV-ITRs. **(B)** Library design strategy. **(C)** *In cellulo* workflow. **(D)** *In vivo* workflow.

We benchmarked each with an existing 217 regulatory element library^8^ that included a mix of machine learning-prioritized and non priortized candidate neuronal transcriptional enhancers,^3^ each with reference and variant alleles from individuals with autism and unaffected siblings^33^ (**Figure 1B**). The library also included shuffled controls (random sequences, matched for GC content) to allow for an empirical definition of enhancers and repressors via comparison to these as the null distribution. Each sequence was cloned into 3’UTR such that it served both as an enhancer and was expressed in UTR as a unique sequencing barcode (**Supplementary Figure S1, Supplementary Table S1**).

For *in cellulo* assays, human HEK293T and mouse Neuro2A (N2A) cells were transfected with each promoter-specific library, and RNA was harvested 48 hours post-transfection (**Figure 1C**). For *in* vivo assays we selected a subset of promoters for testing: minP (data from ^8^), SV40, hsp68, CMV, and PGK (**Figure 1D**). These were packaged into AAV vectors and delivered into mice at postnatal day 1 (PND1) and aged to PND15 (**Figure 1D**). At PND15, cortical tissue was dissected and processed through two parallel workflows: nuclei isolation, mRNA extraction, followed by library preparation and sequencing to quantify enhancer-driven reporter expression, and immunofluorescence imaging to assess transduction efficiency, spatial distribution, and cell-type specificity of AAV-mediated transgene expression across the different promoter constructs.

### Promoter Choice Shapes Baseline Expression, Cell-Type Specificity, and Reproducibility Across Systems

We first evaluated how promoter strength and cell-type influence reporter activity, and reproducibility within our ISOMPRA platform, across both *in cellulo* and *in vivo* systems. To assess whether promoter choice impacted protein expression, we surveyed crimson fluorescence intensity via microscopy (**Figure 2A, Supplementary Figure S2**). We observed in both cell lines a general increase in protein expression in the anecdotally stronger promoters, though with some visual differences by cell line. We therefore quantified these observations transcriptionally: *In cellulo,* RT-qPCR confirmed that minimal promoters (minP, miniCMV) produced the lowest baseline output, while strong promoters (CMV, PGK) achieved the highest levels of reporter expression (**Figure 2B**). Because miniCMV consistently yielded lower signal and reduced reproducibility compared to standard minP, we excluded it from subsequent MPRA analyses. Although the ordinal ranking of promoter strength was broadly preserved across cell types, the magnitude differed: CMV preferentially expressed in HEK293 cells, and PGK in N2A cells (**Figure 2B**). This bias indicates promoter activity reflects interactions with the cellular regulatory milieu.

**Figure 2:**
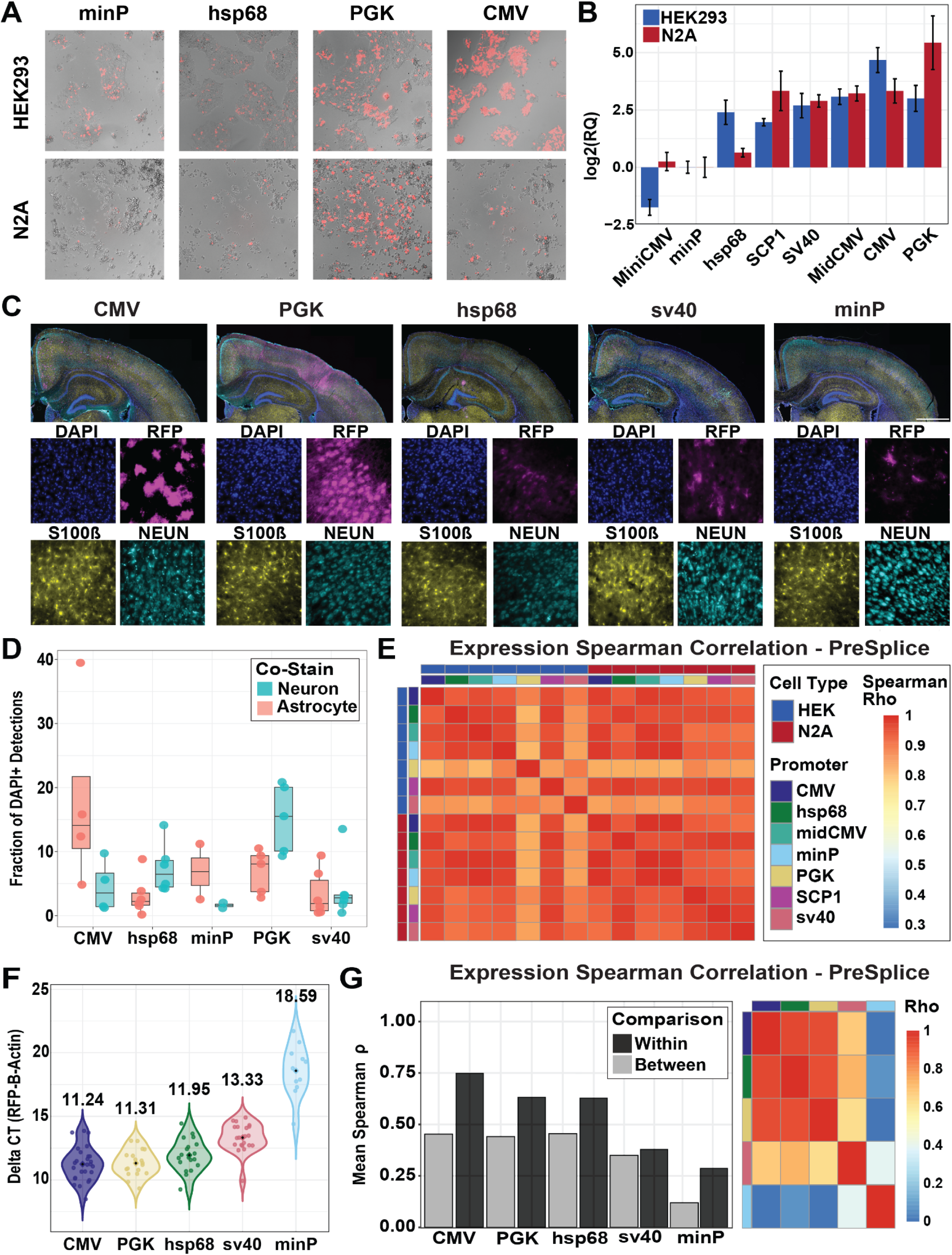
Promoter Choice Shapes Baseline Expression, Cell-Type Specificity, and Reproducibility Across Systems. (A) Representative images of promoter–cell-type combinations for four selected promoters (minP, hsp68, PGK, CMV): top row = HEK293, bottom row = N2A. (B) Mean log₂(RQ = Relative to minP, normalized to Beta-Actin) expression values for each of the eight promoter backbones in HEK293 (blue) and N2A (red) cells; error bars indicate SEM. (C) Representative fluorescence microscopy images at 20X and 40X showing RFP expression driven by four different promoters in the mouse brain, with co-IF for S100B (astrocytes) and NeuN (neurons) (Scale Bar; 20X Image = 1000µm, 40 X Image 250 µm) (D) Immunofluorescence quantification of S100B (Pink) positive and Neun (Teal) positive cells as a fraction to all DAPI+ detections. (E) Spearman correlation heatmap for log₂(RNA/DNA) expression across promoter × cell-type replicates *in cellulo* from pre-splice libraries (F) Violin plots showing qPCR ΔCT (RFP–β-Actin) values for each promoter *in vivo*. (G) Average Spearman correlation analysis *in vivo*. Black bars = within-promoter correlation; grey bars = between-promoter correlation.

Similarly, *in* vivo we identified differential baseline expression across promoter constructs (**Figure 2C, Supplementary Figure S9**). Consistent with *in cellulo*, we observed a clear hierarchy of promoter strength: minP produced sparse, barely detectable fluorescence, while intermediate promoters (hsp68 and SV40) showed moderate expression in scattered cells. PGK and CMV drove robust, widespread expression, with PGK showing more uniform coverage across cells and CMV displaying more intense signal in individual cells. These patterns indicate our promoters show similar strength hierarchy *in vivo*, yet the morphology of labeled cells suggests differential activity across cell types.

We thus co-labeled crimson with neuronal and astrocytic markers (Neun and S100B). QuPath quantification confirmed that promoter choice influences both number of labeled cells and cell-type specificity (**Figure 2C, Supplementary Figure S9**): reporter expression was detected in both neuronal and astrocytic populations for every promoter, yet the relative distribution between these cell types varied substantially. Specifically, CMV and minP preferentially drove expression in astrocytes, whereas PGK and hsp68 were enriched in neurons. In contrast, SV40 exhibited no clear cell-type preference (**Figure 2C,D)**. Qualitatively, PGK expression appeared to be strongest in deeper layer neurons. Overall, this has important implications for MPRA experiments, as promoter-dependent cell-type bias will directly shape the RNA pool from which regulatory element activity is quantified.

Consistent with our *in cellulo* results, promoter strength measured by fluorescence was concordant with RNA abundance by qPCR, confirming that stronger promoters increase transcriptional output and that the observed differences in labeling intensity reflect differences in reporter RNA levels rather than post-transcriptional effects (**Figure 2F**).

We next assessed reproducibility of MPRA measures, after confirming the elements were represented in all libraries (**Supplementary Figure S3**), sequencing deeply, so sequencing depth would not be a source of variance (∼23,000 reads per RE). We sequenced both pre-spliced RNA (the most direct measure of new transcription, but with a lower starting abundance which may add variance), as well as post-spliced RNA (which is more abundant, but is influenced by both transcription and RNA stability). We first assessed the correlation between regulatory element barcode counts per million (CPM) across samples, which were highly consistent. Therefore, we normalized RNA counts to DNA counts across promoter by cell-type replicates (**Figure 2E, Supplementary Figure S4**). As hypothesized, the strong promoters delivered higher reproducibility (ρ > 0.90), relative to weaker promoters (ρ ≈ 0.70–0.80) across replicate-to-replicate comparisons (**Supplemental Figure S4**).

*In vivo*, we performed Spearman correlation analysis examining both within-promoter reproducibility across biological replicates and between-promoter similarity of expression patterns (**Figure 2G, Supplementary Figure S10-11**). Within-promoter correlations revealed marked differences: the two strong promoters, CMV, PGK, and intermediate hsp68, showed strong inter-replicate correlations (ρ=0.748, 0.632, and 0.628 respectively), while minP and SV40 displayed substantially lower reproducibility (ρ=0.287–0.378), suggesting increased technical noise when basal promoter activity is limited. Between-promoter correlations showed moderate similarity among strong promoters (ρ ∼ 0.45), but minP showed marked reduction (ρ=0.121). The low between-promoter correlation for strong promoters is primarily driven by minP’s divergent behavior rather than fundamental differences among CMV, PGK, and hsp68 (**Figure 2G, Supplemental Figure S11**). These patterns reveal that promoter strength critically determines both measurement reproducibility of regulatory activity across contexts, aligning with our qPCR observations and the principle that lower baseline expression from weak promoters increases technical noise and may reduce signal-to-noise ratios for detecting regulatory element activity.

### Promoter Identity Dominates Expression Variance and Shapes Dynamic Range

We first asked whether genomic sequences overlapping SNPs drive greater expression than shuffled controls, and whether stronger promoters attenuate or amplify any such regulatory element activity. Reference sequences drove slightly higher expression than shuffled controls on average, though both exhibited wide activity ranges, and promoter strength showed little effect on overall activity levels (**Figure 3A**). This is expected given that our library contains a heterogeneous mixture of prioritized and non prioritized SNP-overlapping sequences rather than annotated enhancers alone.

**Figure 3:**
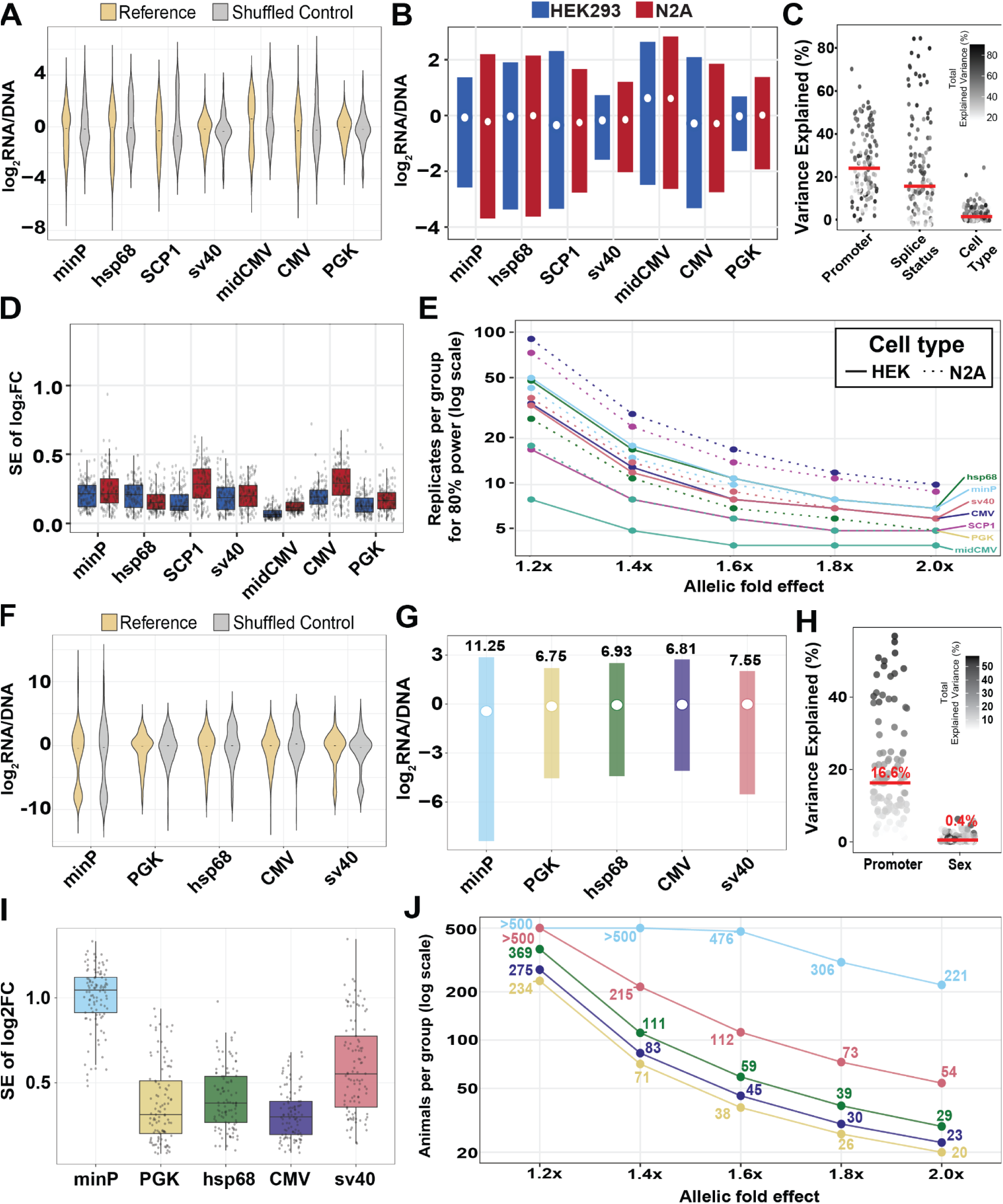
Promoter Identity Dominates Expression Variance and Shapes Dynamic Range. (A) Violin plots comparing expression distributions between reference elements (gold) and shuffled controls (gray) across seven promoters *in cellulo*. (B) Dynamic range per promoter in HEK293 (blue) and N2A (red), defined as the span between the 10th and 90th percentiles of reference element activity; white circles mark medians.(C) Total variance in element activity explained by each experimental factor (promoter, splice status, cell type) *in cellulo*. Red line = median variance explained per factor; point shading = overall R². (D) Standard error of per-element log2 fold change across biological replicates, by promoter and cell type, *in cellulo*. Boxes show median and IQR; points are individual elements. (E) Biological replicates per group required for 80% power to detect allelic effects of 1.2× to 2.0×, by promoter and cell type. Solid lines, HEK293; dotted lines, N2A; colour denotes promoter. Power computed from a one-sample t-test against the non-central t distribution, using the median per-element standard deviation of activity across biological replicates, at the per-test threshold implied by Benjamini–Hochberg control at FDR < 0.1 Log scale; values rounded up to whole replicates. (F) Violin plots comparing expression distributions between reference elements (gold) and shuffled controls (gray) across five promoters *in vivo*. (G) Dynamic range per promoter *in vivo*, defined as the span between the 10th and 90th percentiles; white circles mark medians; numerals give range width in log2 units. (H) Total variance in element activity attributed to promoter and sex *in vivo* (n = 101 elements). Red line = median variance explained per factor; point shading = overall R². (I) Standard error of per-element log2 fold change across biological replicates, by promoter, *in vivo*. Boxes show median and IQR; points are individual elements. (J) Animals per group required for 80% power to detect allelic effects of 1.2× to 2.0×, by promoter, *in vivo*. Computed as in (E). Log scale; values rounded up to whole animals; labels above the ceiling indicate effects not detectable within the search bound.

We next compared how promoter choice affected the dynamic range of activity to determine whether different promoters altered the assay’s capacity to resolve variation in regulatory activity. We defined dynamic range as the span from the 10th to the 90th percentile of reference sequence activity. Across promoters, dynamic range was fairly equal, ranging from ∼1.9–5.5 log2 in HEK293s, and ∼3.2–6 log2 in N2As. Of note, promoter choice had more impact on dynamic range in HEK293s(e.g, PGK having range of 1.96 log2; **Figure 3B**).

As promoter choice and cell type both had an effect on dynamic range, we further explored element-wise contribution of promoter, cell type, and splice status (a term included to detect posttranscriptional effects, such as changes in stability)^5^ to assess whether stability, promoter, or cell differences change dynamic range. Promoter identity consistently explained the largest fraction of expression variance (∼25%), surpassing splice status (∼16%) and cell type (∼2%) (**Figure 3C**) - thus promoter choice strongly influences the performance of many enhancers.

To quantify the consequences of this for measurement precision, we computed the median per-element standard error of log2 fold change across biological replicates for each promoter (**Figure 3D**). Lower standard error reflects more reproducible measurement and therefore greater confidence in distinguishing element activities. Differences between promoters were modest *in cellulo* and may reflect promoter- and cell-type-dependent variation in transcriptional output, transcript stability, or other sources of experimental noise.

We next translated these precision estimates into explicit sensitivity bounds, computing the biological replicates per group required for 80% power to detect allelic effects of 1.2× to 2.0× for each of seven promoters in both cell types. Power was evaluated against the non-central T distribution at the per-test threshold implied by Benjamini–Hochberg control at FDR < 0.1 (**Figure 3E**). Required replicate numbers fell monotonically with increasing target effect across all promoters and both cell types, spanning between the 1.2× and 2.0× targets. At 2.0×, requirements converged to a narrow band of 5–12 replicates per group irrespective of promoter or cell type, indicating that large allelic effects are detectable in any of the promoters tested. Cell type exerted a comparatively modest influence: N2A consistently required slightly more replicates than HEK293 at matched promoter and effect size, but this separation was small relative to the spread across promoters and the two cell types overlapped at effects of 1.6× and above.

As AAV based methods of expression *in vivo* are substantially noisier compared to *in cellulo*^5^, we examined these baseline differences *in vivo*. We generated libraries from 78 animals (14-18 per promoter including those from ^8^), with both sexes represented so we could also include sex in the model to identify any sex-influenced enhancers. Given the high number of samples, we initially only sequenced the pre-spliced RNA libraries, as these provide the most direct measure of transcription, thus we removed splice-status from the model. As *in cellulo*, reference sequences drove modestly higher expression than shuffled controls, with both classes spanning a broad activity range across all five promoters tested (**Figure 3F**). Dynamic range, by contrast, diverged sharply between promoters: the four strong promoters were closely comparable (6.75–7.55 log2 units), whereas minP was substantially wider at 11.25 log2 units (**Figure 3G**). This asymmetry reflects a detection floor rather than added sensitivity. All five promoters reached a similar upper percentile (+2.0 to +2.8), and because baseline expression under minP approaches the limit of detection, elements that fail to activate yield sparse RNA counts and correspondingly extreme, unstable log ratios.

To determine whether a promoter-by-sex interaction contributed to this difference, we fitted element-wise models with promoter and sex as predictors (**Figure 3H**). Promoter identity explained 16.6% of variance on average (∼20–40% for most elements), substantially exceeding sex at 0.4% (∼0–5%), although the relative magnitude varied across elements. Sex therefore contributes little to the variance structure of the *in vivo* assay.

Measurement precision *in vivo* differed markedly by promoter, in contrast to the comparatively uniform picture *in cellulo*. Median per-element standard error ranged from 0.28–0.30 log2 units for CMV and PGK to ∼1.05 under minP (**Figure 3I**), implying that an element must produce a substantially larger effect under minP to reach significance.

Applying the same power framework to the *in vivo* arm made the consequences of this explicit (**Figure 3J**). Unlike *in cellulo*, promoter strength was a substantial determinant of statistical sensitivity, with a roughly 8–10-fold difference in required cohort size between the strong CMV and PGK promoters and the weak minP promoter at matched effect size, tracking the precision differences in **Figure 3I**. Required cohort sizes were also one to two orders of magnitude higher than required *in cellulo*: at a 2.0× allelic effect the best-powered promoter required approximately 20–29 animals per group and minP required 221, while at 1.2× the requirement exceeded 500 animals for several promoters, beyond any feasible *in vivo* design. At the cohort sizes used here (14–18 per promoter), the *in vivo* assay was therefore powered to detect larger allelic effects under the strong promoters only, and element-level negative results *in vivo* should be read as absence of a large effect rather than as evidence of no effect.

### Functional Classification of Enhancers and Repressors Across Promoters and Contexts

We next asked whether promoter choice interacts with individual elements in ways that change biological interpretation, for example, converting an apparent enhancer into a repressor. Elements passing quality-control filtering (**see Methods**) were classified as enhancers or repressors by comparison to shuffled controls, across seven promoters *in cellulo* (both cell types and splice statuses) and five promoters *in vivo* (both sexes) (**Figure 4; Supplementary Figures S5–S7, S12**). Because the promoters differ substantially in statistical power (**Figures 3E, 3J**), we did not rely on comparing per-promoter significance calls alone, which would convert power differences into apparent promoter dependence. Instead we fitted an explicit Element × Promoter interaction and tested whether element activity differed significantly between promoters (**see Methods**).

**Figure 4:**
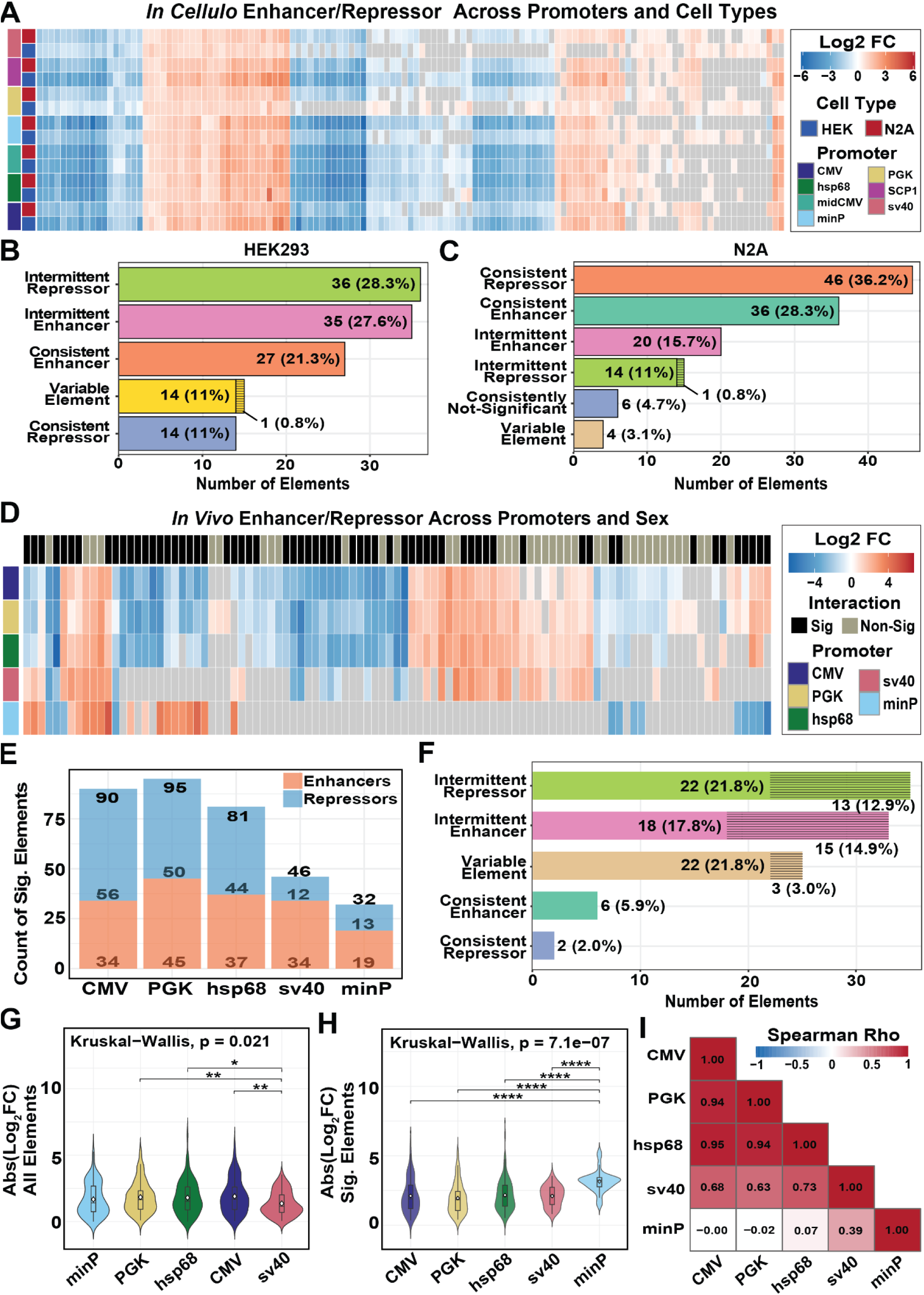
Functional Classification of Enhancers and Repressors Across Promoters and Contexts. (**A**) Heatmap of log₂ fold-change (Ref vs. shuffled controls) for all elements passing quality control across seven promoters in HEK293 and N2A cells, *in cellulo*. Rows are annotated by cell type (blue, HEK; red, N2A) and promoter; grey cells denote elements with insufficient coverage for testing. (**B–C**) Categorical classification of regulatory elements by consistency of effect across promoters in (**B**) HEK293 and (**C**) N2A cells, *in cellulo*. Bars show the number and percentage of elements assigned to each category. (**D**) Heatmap of log₂ fold-change (Ref vs. shuffled controls) across five promoters in males and females, *in vivo*. The upper annotation bar denotes elements with a significant (black) or non-significant (grey) Element × Promoter interaction. (**E**) Stacked bar plot of the number of significant enhancers (orange) and repressors (blue) per promoter, *in vivo* (FDR < 0.1). (**F**) Categorical classification of regulatory elements *in vivo*, resolved using the Element × Promoter interaction test. Elements are classified as consistent enhancers or repressors (same direction and significance across all promoters), promoter-dependent enhancers or repressors (significant interaction), switching (direction of effect reverses between promoters with a significant interaction), detection-limited (apparent intermittency explained by unequal power, interaction not significant), or apparent reversal with a non-significant interaction. (**G**) Violin plots of |log₂ FC| for all elements across promoters, *in vivo*, with Kruskal–Wallis test and pairwise Wilcoxon comparisons. (**H**) Violin plots of |log₂ FC| for significant elements across the five *in vivo* promoters, with Kruskal–Wallis test and pairwise Wilcoxon comparisons (ns, not significant; \**p < 0.05;* \*\**p < 0.01;* ****p < 0.0001). Boxplots show median and IQR; diamonds denote the mean. **(I**) Spearman correlation matrix of enhancer/repressor log₂ fold-changes across the five promoters, *in vivo*.

#### In cellulo classification

Hierarchical clustering of element-wise effects revealed clear organizational structure (**Figure 4A**). Clusters segregated primarily by regulatory element rather than by promoter, indicating that elements are generally classified as enhancers or repressors consistently across promoter contexts. Interaction testing nonetheless identified significant Element × Promoter interactions for the majority of elements: although the direction of effect is conserved, their magnitude depends on promoter strength. A smaller subset (11% in HEK293 and 3.1% in N2A; e.g. elements overlapping rs1743189249 and rs1231573088) showed interactions that altered the direction of effect, indicating promoter identity can sometimes dramatically alter regulatory function in the ISOMPRA assay.

To interpret these patterns categorically, we classified elements as consistent enhancers or repressors (same direction of effect across all promoters), intermittent enhancers or repressors (significant activity only with some promoters), or variable (direction of effect switching between promoters). Within each category, we primarily highlight elements where apparent promoter dependence was statistically supported (p<0.05 for all comparisons, solid colors). However, to illustrate how 100% of the elements might be categorized, we also show the presumptive category for the remaining elements as dashed boxes, (**Figures 4B–C**).

Classification differed markedly between cell types. In HEK293, effects were relatively balanced but skewed toward intermittent activity: 36 intermittent repressors (28.3%), 35 intermittent enhancers (27.6%), 27 consistent enhancers (21.3%), and 14 consistent repressors (11%), with 14 elements (11%) classified as variable, switching between enhancement and repression depending on promoter choice. N2A exhibited a more deterministic landscape dominated by consistent repressors (46, 36.2%) and consistent enhancers (36, 28.3%), with intermittent enhancers (20, 15.7%) and intermittent repressors (14, 11%) less prominent than in HEK293, and only 4 elements (3.1%) classified as variable. A further 6 elements (4.7%) in N2A were consistently non-significant.

#### In vivo classification

*In vivo*, initial analysis revealed no significant sex interaction with element expression after FDR correction, enabling us to combine male and female samples for downstream analyses. Heatmap visualization (**Figure 4D**) revealed elements formed distinct clusters segregated primarily by regulatory identity (enhancer vs. repressor) and secondarily, by promoter stronger promoters (CMV, PGK, hsp68) clustering together.

The total number of significant elements recovered likewise varied with promoter (**Figure 4E**). At FDR < 0.1, PGK identified 95 significant elements, CMV 90 and hsp68 81, compared with 46 for SV40 and 32 for minP. This difference was driven predominantly by repressor detection: the three stronger promoters each recovered roughly four-fold more repressors than SV40 or minP (56, 50 and 44 versus 12 and 13), whereas enhancer counts were comparable across CMV, PGK, hsp68 and SV40 (34–45) and reduced only under minP (19). Weak promoters therefore constrain the assay asymmetrically, limiting sensitivity to repression far more than to activation, consistent with the expectation that detecting a decrease in expression requires sufficient basal output to decrease from.

Categorical classification *in vivo* revealed considerably greater promoter dependence than *in cellulo* (**Figure 4F**). Of the elements classified, only 8 behaved uniformly across all promoters (consistent enhancers, 6, 5.9%; consistent repressors, 2, 2.0%). The largest categories were elements whose direction of effect reversed between promoters (switching, 22, 21.8%) and elements acting as repressors in a promoter-dependent manner (22, 21.8%), followed by promoter-dependent enhancers (18, 17.8%). Together, 62 elements (61.4%) showed statistically supported promoter dependence. A further 28 elements (27.7%) were classified as detection-limited (enhancer, 15, 14.9%; repressor, 13, 12.9%), where apparent intermittency was consistent with unequal detection power rather than a significant interaction, and 3 elements (3.0%) showed an apparent reversal of direction that was not significant. Thus ∼⅓ of the elements that appear promoter-dependent from significance are better explained by differences in power. Overall, the remaining promoter dependence could reflect changes in promoter strength, or in preponderant cell type, as both vary with promoter (**Figure 2**).

Effect sizes differed across promoters among all elements (**Figure 4G**) and among the significant subset (**Figure 4H**). Notably, when examining the significant subset, minP produced significantly larger absolute effect sizes than every other promoter (post-hoc test: Kruskal–Wallis p = 7.1 × 10⁻⁷; **Figure 4H**). However, this signature is most parsimoniously explained by the low precision under minP (**Figure 3I**): only elements with unusually large effects are powered, inflating the apparent effect size of those reach p<.05. However, we cannot formally exclude that minP operates in a distinct regulatory regime in which responsive elements produce more dramatic transcriptional changes.

Given the prevalence of promoter-dependent classifications, we next asked how well element-level effects agree across promoter libraries. Pairwise Spearman correlations of log2 fold changes (**Figure 4I**) showed strong concordance among the stronger promoters (hsp68–CMV ρ = 0.95; CMV–PGK ρ = 0.94; hsp68–PGK ρ = 0.94), moderate correlation for SV40 (ρ = 0.63–0.73 with the strong promoters), and near-zero correlation for minP with all promoters except SV40 (ρ = −0.02 to 0.07 with CMV, PGK and hsp68; ρ = 0.39 with SV40). Enhancer and repressor effects are therefore partially transferable across promoters of similar architecture, with promoter strength influencing both true concordance and the precision with which concordance can be observed.

### Allelic and Splice Interaction Effects Reveal Promoter- and Context-Dependent Variant Modulation

Prior analyses focused on element-level effects, which are presumed to be larger than impacts of single bases. To assess whether regulatory sequence variants within regulatory elements differentially affect transcriptional output, we compared the activity of reference and alternate alleles across all variants, promoters. We both screened for alleles that reliably alter transcriptional output, but also gauged how promoter choice influences sensitivity for allelic effects.

#### Allelic effects in cellulo

As promoter identity drove the largest proportion of variance in our prior models (**Figure 3C**), we tested for interactions between allele, splice status, and cell type separately within each of the seven promoters. Using a linear model of expression on allele and splice status (Expression ∼ Allele × SpliceStatus), we identified significant allelic effects (FDR < 0.1) for a subset of variants across all seven promoters (**Figure 5A; Supplementary Figure S8**).

**Figure 5:**
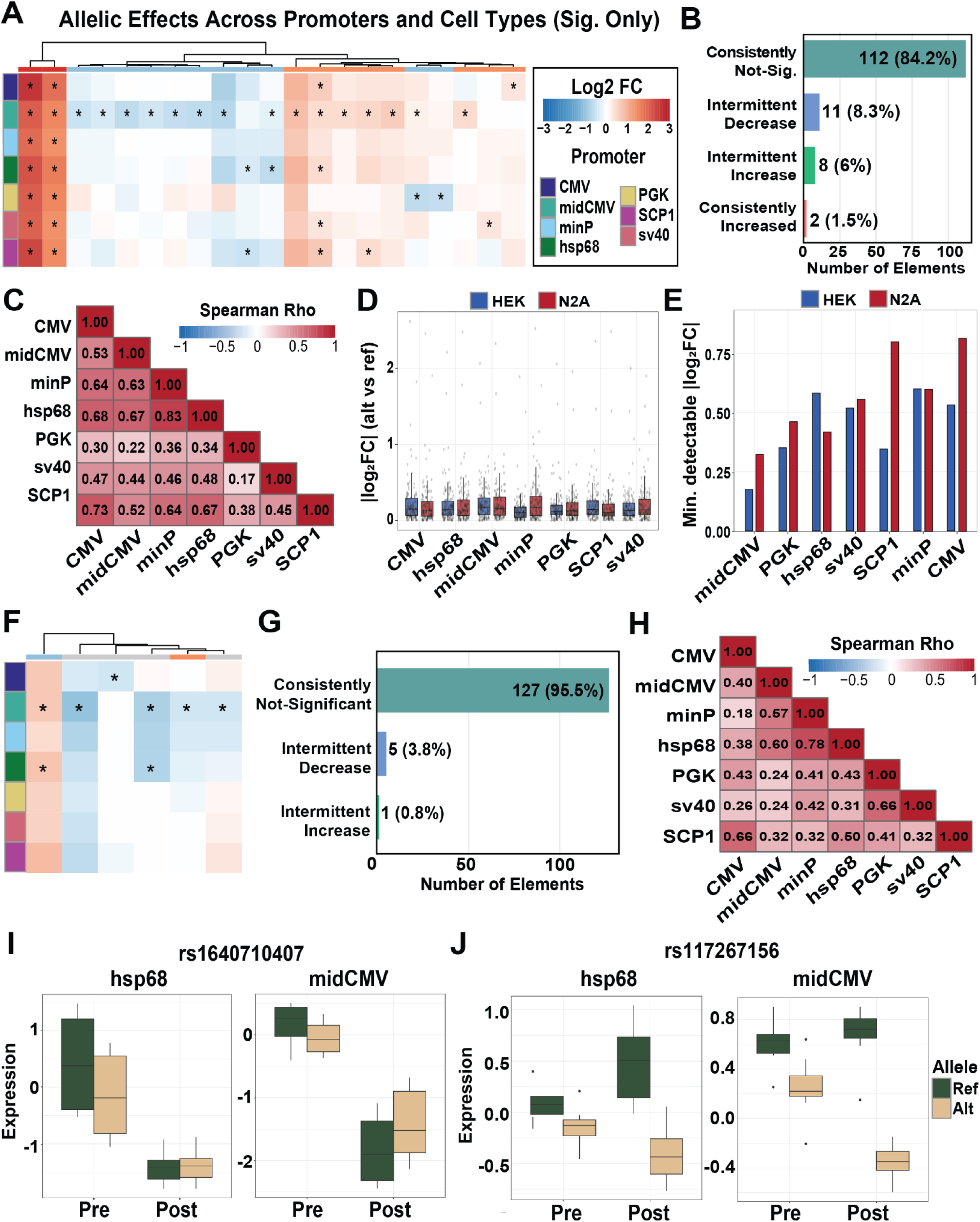
Allelic and Splice-Status Effects Reveal Promoter- and Context-Dependent Variant Modulation *in cellulo*. **(A)** Heatmap of log₂ fold-change (Alt vs. Ref) for regulatory elements with a significant allelic effect in at least one condition (FDR < 0.1) across seven promoters and two cell types, *in cellulo*. Rows are annotated by promoter; columns are hierarchically clustered; asterisks denote FDR < 0.1. **(B)** Categorical classification of regulatory variants by consistency of allelic effects across promoters, *in cellulo*. **(C)** Spearman correlation matrix of allelic effect sizes (log₂ FC, Alt vs. Ref) across the seven promoters, *in cellulo*. **(D)** Distribution of absolute allelic effect sizes (|log₂ FC|, Alt vs. Ref) for each promoter in HEK293 (blue) and N2A (red) cells. Boxplots show median and IQR; points are individual elements. **(E)** Minimum detectable |log₂ FC| for each promoter in HEK293 (blue) and N2A (red) cells, computed from the per-element variance across biological replicates. **(F)** Heatmap of allelic effect sizes for variants with a significant allele × splice-status interaction, comparing pre-spliced and post-spliced fractions across promoters, *in cellulo*. Asterisks denote FDR < 0.1. **(G)** Categorical classification of variants based on allele × splice-status interaction patterns. **(H)** Spearman correlation matrix comparing allelic effect sizes between pre- and post-spliced RNA across the seven promoters. **(I–J)** Representative examples of significant allele × splice-status interactions for **(I)** rs1640710407 and **(J)** rs117267156, each shown for the hsp68 and midCMV promoters. Boxplots show normalised expression for the reference (green) and alternate (tan) alleles in pre- and post-spliced libraries; boxes show median and IQR, whiskers 1.5 × IQR.

Of the 133 variants tested, 112 (84.2%) showed no consistent allelic effect (**Figure 5B**). The remaining 21 (15.8%) showed either consistently increased activity across promoters (2, 1.5%) or intermittently altered activity, defined as significantly increased or decreased activity under at least one but not all promoters (19 variants; intermittent increase 8, 6.0%; intermittent decrease 11, 8.3%). No variant showed consistently decreased activity across all promoters. Only one variant (rs1489609799) showed a significant allele × promoter interaction producing opposing directions of effect, indicating that such reversals occur but are rare.

Among variants reaching significance under at least one promoter, the direction of effect was largely preserved under the remaining promoters even where significance was not attained: in **Figure 5A**, non-significant cells within a row typically share the sign of the significant ones and differ principally in magnitude. This pattern is consistent with intermittent classification arising from variation in detection power across promoters rather than from genuinely promoter-restricted allelic activity.

The small fraction of variants reaching significance anywhere suggests that many variants exert effects below our detection threshold rather than no effect at all. Therefore, we next asked whether allelic effects, regardless of significance, are coordinated across promoters. Pairwise Spearman correlations of allelic log2 fold changes (**Figure 5C**) showed partial coordination, with the highest correlation between hsp68 and minP (ρ = 0.83) and markedly lower correlations for PGK (ρ = 0.17–0.38). Unlike *in vivo*, minP precision *in cellulo* was comparable to that of the other promoters (**Figure 3D**), so its correlations are not appreciably attenuated by measurement error. The low correlations involving PGK are not accounted for by promoter strength or by measurement precision, and the basis for this divergence remains unclear.

To determine whether the low rate of significant allelic effects reflects biology or limited detection power, we compared the magnitude of observed allelic effects with the minimum detectable effect for each promoter and cell type (**Figures 5D–E**). Absolute allelic effect sizes were small and broadly comparable across all seven promoters in both cell types (median |log2 FC| ≈ 0.2–0.3; **Figure 5D**), indicating that no promoter systematically amplified allelic effects *in cellulo*. The minimum detectable |log2 FC|, by contrast, varied several-fold across promoters and cell types (**Figure 5E**), ranging from ∼0.17 (midCMV in HEK293) to ∼0.82 (CMV in N2A). Because the majority of allelic effects fall below the detection threshold, promoter choice governs which subset of true allelic effects is recoverable. Notably, the promoters offering the greatest allelic sensitivity (midCMV, PGK) were not the strongest promoters but those with the lowest per-element standard error (**Figure 3D**).

#### Splice-status × allele interactions

Measuring pre- and post-spliced libraries together allowed allelic effects on transcription to be distinguished from effects on transcript stability. Of the 21 variants with significant allelic effects, 6 (28.6%) showed detectable stability effects and are therefore attributable to post-transcriptional rather than transcriptional mechanisms.

Formally testing for allele × splice-status interactions identified a modest number of significant cases (**Figures 5F–G**). This analysis was restricted to the 133 variants, 127 (95.5%) showed no significant interaction, 5 (3.8%) showed intermittent decreases in allelic effect depending on splice status, and 1 (0.8%) showed an intermittent increase. Correlation of stability effects between promoters was positive but variable (**Figure 5H**; ρ =0.18-0.78). Two variants with significant allele × splice-status interactions are shown as representative examples (**Figures 5I–J**): for rs1640710407 and rs117267156, the allelic effect differs both in magnitude and in direction between pre- and post-spliced fractions under both hsp68 and midCMV.

### Allelic Effects *in vivo* using pre-spliced primers are influenced by promoter strength

Similar to our *in cellulo* analyses, we ran a linear model (Expression∼Allele) and identified significant effects of allele (FDR < 0.1) across all five promoters (**Figure 6A, Supplementary Figure 13**) *in vivo*. Of the 96 variant–promoter combinations tested, 87 (90.6%) showed no significant allelic effect (**Figures 6A–B**), with 8 elements (8.4%) demonstrating intermittent effects (intermittent increase, 4, 4.2%; intermittent decrease, 4, 4.2%) and a single element (1.0%) showing a consistent increase across promoters. To determine whether allelic effects were coordinated across promoters regardless of statistical significance, we calculated pairwise Spearman correlations of log₂ fold changes between alleles across all promoters (**Figure 6C**). Pairwise correlations showed moderate concordance across most promoter pairs (ρ = 0.28–0.57), with the strongest correlation between hsp68 and PGK (ρ = 0.57), while minP again showed the weakest correlations (ρ = 0.28–0.34).

**Figure 6:**
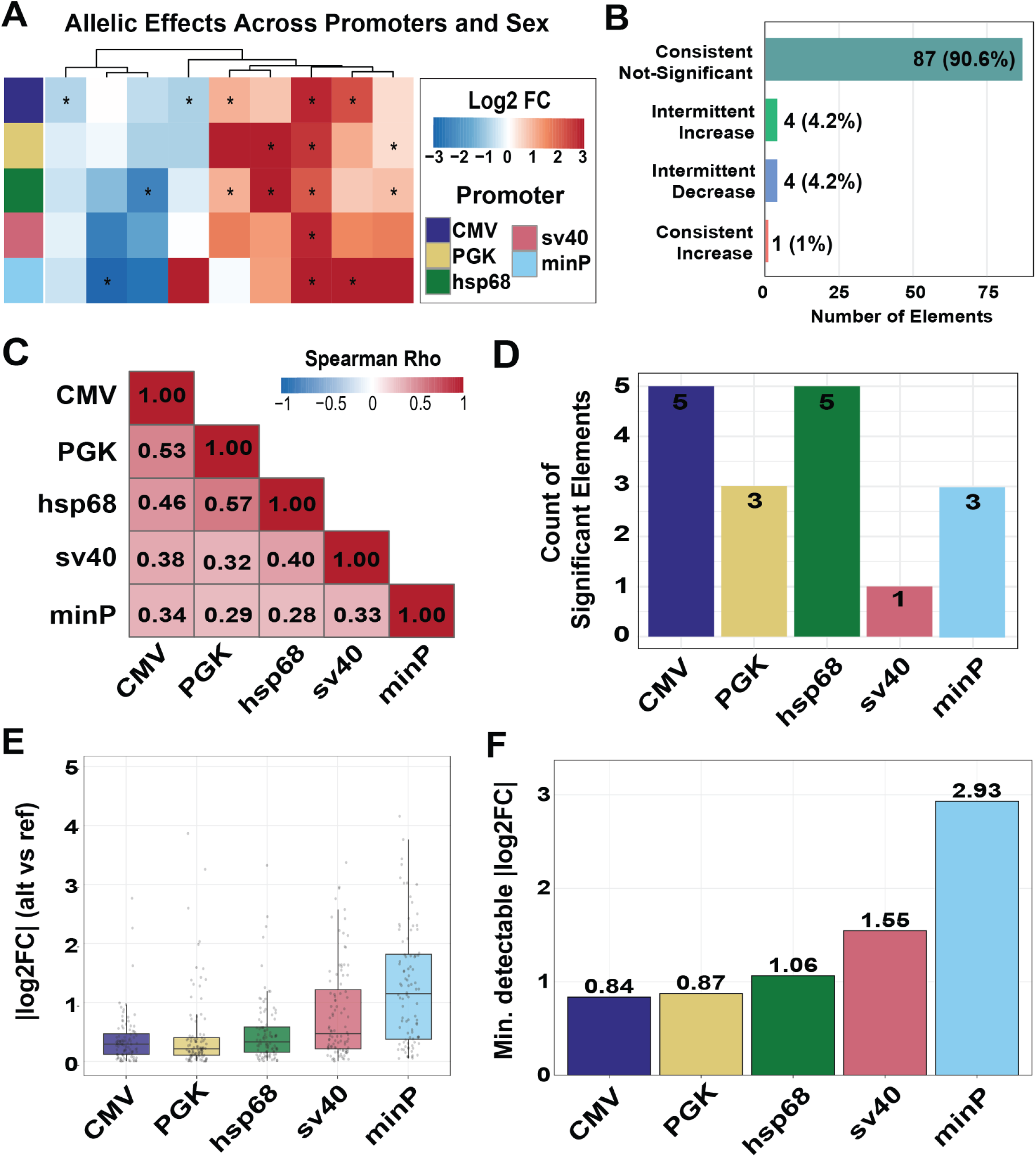
Allelic Effects *in vivo* Are Rare and Bounded by Promoter Detection Limits. **(A)** Heatmap of log₂ fold-change (Alt vs. Ref) for regulatory elements with a significant allelic effect in at least one condition (FDR < 0.1) across five promoters and both sexes, *in vivo*. Rows are annotated by promoter; columns are hierarchically clustered; asterisks denote FDR < 0.1. **(B)** Categorical classification of regulatory variants by consistency of allelic effects across promoters, *in vivo*; bars show the number and percentage of variant–promoter combinations per category. **(C)** Spearman correlation matrix of allelic effect sizes (log₂ FC, Alt vs. Ref) across the five promoters, *in vivo*. **(D)** Number of elements with a significant allelic effect (FDR < 0.1) per promoter, *in vivo*. **(E)** Distribution of absolute allelic effect sizes (|log₂ FC|, Alt vs. Ref) for each promoter, in vivo. Boxplots show median and IQR; points are individual elements. **(F)** Minimum detectable |log₂ FC| for each promoter *in vivo*, computed from the per-element variance across biological replicates; values above bars denote the detection threshold for each promoter.

Overall, CMV and hsp68 each detected 5 significant elements, PGK 3, and the weaker SV40 and minP 1 and 3 respectively (**Figure 6D**). These counts should not be read as a direct ranking of promoter sensitivity. Because promoter choice also determines which cell types contribute to the recovered RNA (**Figure 2C,D**), each promoter samples a partially distinct regulatory environment, and an allele acting in only one compartment will be recoverable under some promoters and invisible under others irrespective of transcript yield. Consistent with this, PGK and CMV have near-identical detection limits (0.87 and 0.84; **Figure 6F**) yet differ in the number of alleles recovered. At counts of 1–5 of 96 tests these differences are in any case small, and the minimum detectable effect (**Figure 6F**) is the more interpretable summary of promoter performance.

### Post-Spliced Libraries in Vivo Enhance Detection Power with Strong Promoters

Given that our *in vivo* analyses above were conducted exclusively using pre-spliced libraries, and having observed lower within-promoter reproducibility in our pre-spliced *in vivo* libraries than *in cellulo* we next asked whether preparing post-spliced libraries to analyze jointly from the pre-splice libraries of the same *in vivo* samples could improve reproducibility, enhance detection of allelic effects, and reveal additional splice-form-dependent variant interactions (e.g., mutations changing stability). As we identified only a small fraction of splice status × allele interactions *in cellulo* (4.6%; **Figure 5G**), this comparison also addresses a practical question: whether the added effort of post-spliced library preparation *in vivo* meaningfully improves assay performance over pre-spliced libraries alone, and whether this benefit depends on promoter choice. We focused on one of the strongest (CMV) and weakest (minP).

We first assessed reproducibility of the post-spliced libraries by Spearman correlation of log₂(RNA/DNA) activity between biological replicates (**Figure 7A**). Within-promoter reproducibility diverged sharply between the two promoters: CMV replicates were highly concordant (mean ρ = 0.86), whereas minP remained poorly reproducible (mean ρ = 0.26). Comparison with the pre-spliced libraries from the same animals (**Figure 2G**) shows that this gain is promoter-dependent, CMV improved from ρ = 0.748 to 0.86, while minP was essentially unchanged (ρ = 0.287 to 0.26). This indicates that post-spliced library preparation recovers additional reproducible signal only where basal transcript abundance is sufficient. Between-promoter correlation was low and identical for both (ρ = 0.13), consistent with the divergent behaviour of minP noted in the pre-spliced data.

**Figure 7:**
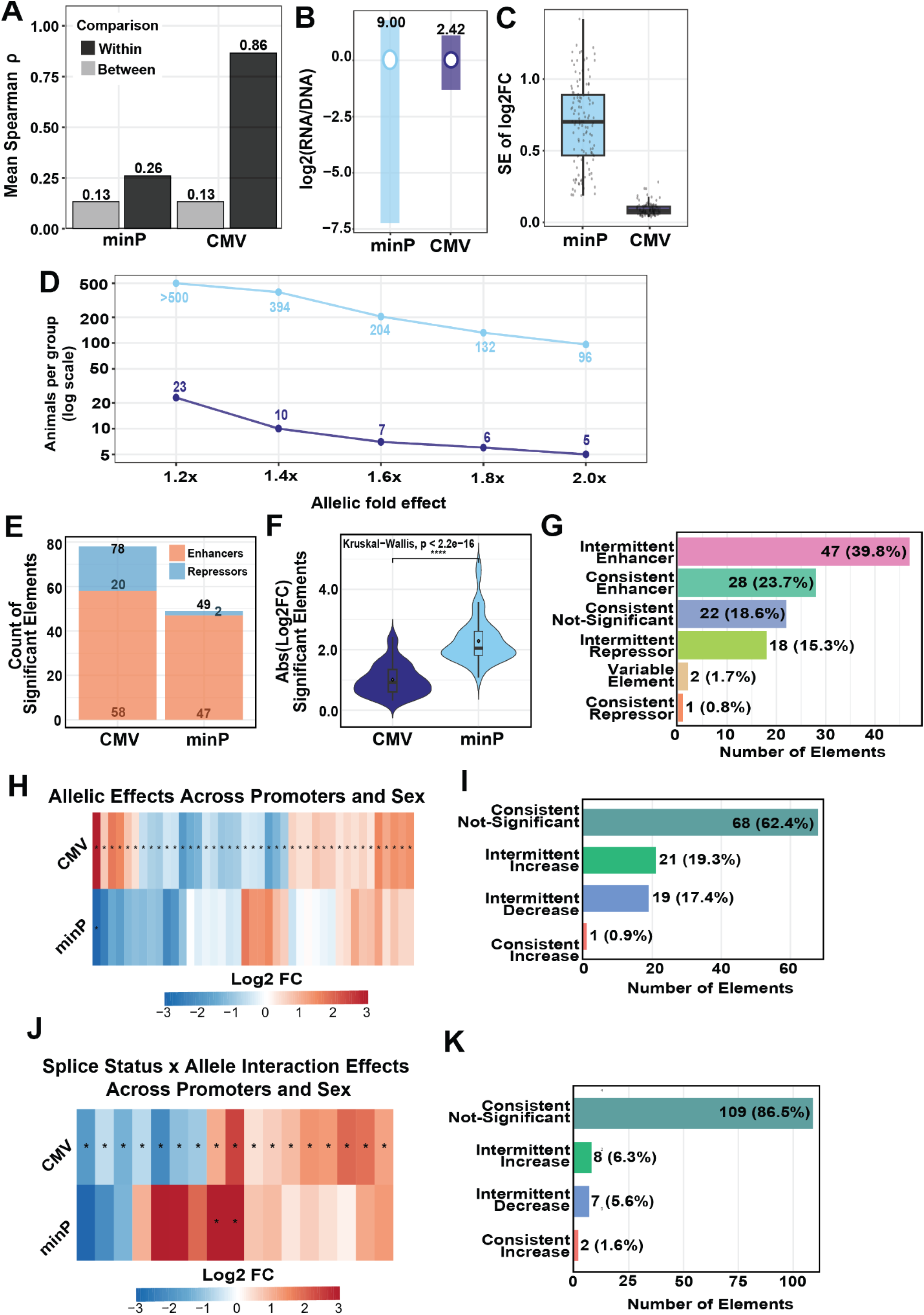
Joint analysis including Post-Spliced Libraries Enhance Detection Power *in vivo* with Strong Promoters. **(A)** Mean Spearman correlation for post-spliced minP and CMV libraries. Black bars, within-promoter correlation across biological replicates; grey bars, between-promoter correlation. **(B)** Span of log₂(RNA/DNA) across elements for post-spliced minP and CMV libraries; values above bars denote the total range in log₂ units, and open circles denote the median. **(C)** Distribution of the standard error of log₂ fold-change estimates for post-spliced minP and CMV libraries. Boxplots show median and IQR; points are individual elements.**(D)** Animals per group required to detect a two-fold change in expression (log₂ FC = 1) at 80% power and a two-sided α of 0.05, computed from the median per-element standard deviation of activity across biological replicates for each post-spliced library. Values are rounded up to whole animals. **(E)** Stacked bar plot of the number of significant enhancers (orange) and repressors (blue) identified by CMV and minP post-spliced libraries (FDR < 0.1)**. (F)** Violin plots of |log₂ FC| for significant elements in CMV and minP post-spliced libraries, with Kruskal–Wallis test (****p < 0.0001). Boxplots show median and IQR; diamonds denote the mean. **(G)** Categorical classification of regulatory elements by consistency of effect across the CMV and minP post-spliced libraries. **(H)** Heatmap of log₂ fold-change (Alt vs. Ref) for allelic effects across promoters and sexes in post-spliced libraries; asterisks denote FDR < 0.1. **(I)** Categorical classification of regulatory variants by consistency of allelic effects in post-spliced libraries. **(J)** Heatmap of splice status × allele interaction effect sizes across promoters and sexes; asterisks denote FDR < 0.1. **(K)** Categorical classification of variants based on splice status × allele interaction patterns.

When examining the post-spliced data alone, promoter difference translated directly into measurement precision. The standard error of log2 fold-change estimates was approximately sevenfold higher under minP than under CMV (median SE ≈ 0.70 versus ≈ 0.10; **Figure 7C**), and individual element estimates under minP spanned a far wider range of log2(RNA/DNA) values (9.00 versus 2.42 log2 units; **Figure 7B**), consistent with sparse barcode recovery rather than a genuinely broader biological dynamic range. Notably, CMV post-splice libraries were much more reproducible than pre-splice alone: comparing **Figure 7B** to **3G** shows a narrower range of effect of 2.42 vs. 6.81 and **Figure 7C** to **3I** shows SE of 0.10 vs. 0.28.

Propagating these variance estimates into the power framework used above (**Figure 3J**), we computed the animals per group required for 80% power across allelic effects of 1.2× to 2.0×, at the per-test threshold implied by Benjamini–Hochberg control at FDR < 0.10 (**Figure 7D**). The two promoters differed by one to two orders of magnitude at every effect size. Under post-spliced CMV, a 2.0× allelic effect required 5 animals per group, rising modestly to 10 animals at 1.4× and 23 animals at 1.2×, placing the full range of effect sizes within reach of a feasible cohort. Under post-spliced minP, the same targets required 96, 394, and more than 500 animals per group respectively, with power remaining below 35% at 40 animals even for a 2.0× effect. Post-spliced library preparation therefore delivers a substantial power benefit, but only when paired with a promoter capable of generating sufficient transcript for recovery; under a minimal promoter, post-spliced libraries still do not render allelic effects detectable at any practical cohort size.

Notably, post-spliced CMV also improved on the pre-spliced CMV libraries, reducing the animals required for a 2.0× allelic effect from 23 to 5 per group (**Figures 3J, 7D**). The gain is attributable to the improvement in per-element precision rather than to any change in effect size, and indicates that for strong promoters the additional library preparation step adds meaningful statistical sensitivity.

We next examined enhancer and repressor activity across both promoters using post-spliced libraries, comparing each element against shuffled controls (**Figures 7E–G**). At FDR < 0.1, CMV identified 78 significant elements (58 enhancers, 20 repressors) compared with 49 under minP (47 enhancers, 2 repressors), a 59% difference between promoters (**Figure 7E**), with repressors comprising 25.6% of CMV’s calls versus 4.1% of minP’s. Relative to the pre-spliced libraries from the same animals (**Figure 4E**), the two promoters moved in opposite directions: minP recovered substantially more enhancers (19 to 47), consistent with post-spliced RNA being more abundant and therefore better sampled at low basal output, whereas CMV recovered fewer repressors (56 to 20). The gain in sensitivity from post-spliced libraries is therefore not expressed as a uniform increase in significant-element counts. Because post-spliced abundance reflects both transcription and stability, elements whose repression is transcriptional may be partially offset at steady state, and the post-spliced measure is best read as complementary to rather than a replacement for the pre-spliced one; which is precisely why we recommend analysing the two jointly. The substantive benefit of the post-spliced libraries lies in precision and in allelic sensitivity (**Figures 7C–D, 7H–I**) rather than in the raw number of elements called significant under a single library type.

We next assessed allelic effects in our joint analysis across promoters and sexes using a linear model (Expression∼Allele) (**Figures 7H–I**). CMV post-spliced libraries identified substantially more significant allelic effects than minP, which recovered only a single significant variant (**Figure 7H**). Of the 109 variant–promoter–sex combinations tested, 62.4% showed no consistent allelic effect (68 elements), whereas 37.6% demonstrated some form of allelic modulation: 21 elements (19.3%) showed intermittent increases in allelic activity, 19 elements (17.4%) intermittent decreases, and 1 element (0.9%) a consistent increase across conditions (**Figure 7I**). This allelic detection rate substantially exceeds the 9.4% observed in our pre-spliced *in vivo* analyses (**Figure 6B**), demonstrating that including post-spliced and pre-spliced CMV libraries jointly offer considerably greater sensitivity for allelic variant detection *in vivo*.

Finally, we examined a more complex linear model including sex; but there were no significant interactions or effects of sex. We therefore simplified our model to splice status × allele interaction (**Figures 7J–K**). The CMV post-spliced libraries again outperformed minP, with substantially more significant interaction effects (**Figure 7J**). Of the 126 elements tested for splice × allele interactions, 109 (86.5%) showed no significant interaction, while 13.5% demonstrated significant splice-promoter-dependent allelic effects: 8 elements (6.3%) showed intermittent increases, 7 (5.6%) intermittent decreases and 2 (1.6%) consistent increases in allelic interaction magnitude (**Figure 7K**). This 13.5% stability interaction rate substantially exceeds the 4.6% observed *in cellulo* (**Figure 5G**), and exceeds what was detectable with minP. Together, these findings demonstrate that joint analysis including CMV-driven post-spliced libraries offer superior power for detecting both transcriptional allelic effects and adding potential to uncover for splice status × allele interactions (i.e., post-transcriptional effects) *in vivo*.

## DISCUSSION

Understanding how promoter strength and cellular context shape regulatory element function is essential for interpreting noncoding variation and for designing reproducible reporter-based assays. Here we test the impact of promoter choice on ISOMPRA, and impacts on sensitivity for regulatory elements and genetic variants effects both *in cellulo* and *in vivo.* Across seven promoters, two cell types and developing mouse cortex, promoter identity was a dominant determinant of expression magnitude, reproducibility, regulatory classification, allelic effect detection, effect size estimation and overall statistical power.

Across both experimental systems, promoter choice explained the largest fraction of expression variance. *In cellulo*, promoter identity accounted for ∼25% of variance, far exceeding contributions from splice status (∼16%) or cell type (∼2%). *In vivo*, promoter choice remained the dominant factor (∼16%), with sex contributing minimally (∼0.4%). These findings are consistent with prior work demonstrating that core promoter motifs and sequence composition strongly influence transcriptional output, dynamic range, and signal-to-noise in MPRAs^11,30,34,35^. Importantly, our element library was composed of genomic fragments overlapping *de novo*, prioritized disease-associated variants rather than curated, validated enhancers. That promoter identity exerts such dominant effects even across this heterogeneous element set underscores the robustness of this finding.

Promoter choice also influenced which classes of element were readily detectable. Contrary to our expectation that high basal activity would limit upward dynamic range, strong promoters, similar to previous publications^36,37^, better identified repressors without losing sensitivity for enhancer detection: *in vivo*, CMV, PGK and hsp68 each recovered roughly four-fold more repressors than SV40 or minP, while enhancer counts were comparable among CMV, PGK, hsp68 and SV40. In contrast, weak promoters limited sensitivity to repression while revealing only strong enhancer activity.

Promoter choice also set the minimum resolvable effect size, and therefore biased the effect sizes reported. Weak promoters returned larger effects among their significant hits, which could be read as access to a distinct, higher-amplitude regulatory regime; our data argue otherwise. Considering all tested elements rather than only significant ones, effect sizes *in vivo* were indistinguishable between minP and the strongest promoters (**Figure 4G**), and minP’s elevation emerged only after filtering on significance (**Figure 4H**). Minimum detectable |log₂ FC| varied 3.5-fold *in vivo*, from 0.84 for CMV to 2.93 for minP (**Figure 6F**), and approximately five-fold *in cellulo* despite comparable underlying effect sizes (**Figures 5D–E**), so weak promoters recover a biased, high-amplitude subset of true effects. Overall, we recommend reporting the minimum detectable effect alongside significant element counts, since the latter is uninterpretable without the former.

Sensitivity was likewise not monotonic with promoter strength, and the optimum shifted between systems. *In cellulo*, intermediate promoters performed best: midCMV and PGK achieved the lowest minimum detectable effects (**Figure 5E**), and hsp68 and midCMV showed the highest allelic correlations (ρ = 0.63–0.83), supporting a “Goldilocks zone” in which activity suffices for reproducibility without compressing dynamic range.

*In vivo*, where transduction and RNA recovery limit the assay, sensitivity tracked promoter strength directly and CMV and PGK were most sensitive (**Figure 6F**), albeit showing preferences for different cell types, with bias towards more glia or more deep-layer neurons respectively. This cell-type bias means that significant-element counts are not directly comparable between promoters. PGK and CMV have near-identical detection limits (0.87 and 0.84; **Figure 6F**), yet PGK recovered fewer significant alleles than either CMV or hsp68, a discrepancy transcript yield alone does not explain. Because all libraries were delivered in the same AAV9 capsid at matched titre, this reflects differences in promoter activity across transduced cell types rather than in transduction itself: an allele acting in only one compartment will be recoverable under some promoters and invisible under others. We cannot resolve this directly here, as our measurements are made on bulk cortical RNA, but Cre-dependent RT approaches that assign reporter signal to defined populations would separate the two. Furthermore, a screen for additional, even more widespread promoters may thus be warranted. The optimal promoter is not fixed but depends on what limits the measurement, arguing for promoter panels benchmarked within the intended system.

A central finding was the prevalence of promoter–element interactions, including elements switching between enhancers and repressors across promoters. Because promoters differ in power, apparent promoter dependence can arise from unequal detection rather than biological promoter interactions, and we therefore implemented Element × Promoter interaction tests. *In vivo*, 59 of 101 elements (58.4%) showed statistically supported promoter interactions; promoter-dependent repressors (21.8%), promoter-dependent enhancers (17.8%) and direction-reversing elements (21.8%), while only 8 (7.9%) behaved uniformly (**Figure 4F**). *In cellulo*, switching was rarer (3–11%, depending on cell type). The greater *in vivo* variability likely reflects promoter cell-type expression bias, which Cre-dependent RT primers^8,23^ could mitigate. We also note that any differences in promoter activity will also be influenced by the ‘filter’ of differences in transduction efficiency across cell types between AAV capsids. Such issues of capsid dependency are thus also important, though examined elsewhere^38,39^.

Allelic effects were detected for a minority of variants: 15.8% *in cellulo* and 9.4% *in vivo* in pre-spliced libraries, consistent with prior reporter assays interrogating de novo variants of unknown significance^40–42^. The low *in vivo* rate is at least partly a sensitivity limit, since the minimum detectable effect *in vivo* was consistently higher than *in cellulo*. Consistent with this, detection improved substantially including post-spliced libraries: 37.6% of combinations showed allelic modulation. Further, splice status × allele interactions rose from 4.6% *in cellulo* to 13.5%. This likely reflects RNA abundance differences between CMV and minP. Full ISOMPRA sensitivity is therefore realised only when post-spliced libraries are paired with a strong promoter.

Among the few robustly impactful alleles, rs163971314, near ARHGEF16, showed consistent allelic effects across all seven promoters and both cell types *in cellulo* and all five promoters *in vivo*, suggesting disruption of a core regulatory feature that functions broadly across cellular environments. Such context-independent variants are strong candidates for mechanistic follow-up and useful positive controls. Splice-interacting variants were uncommon but instructive: for rs1640710407 a clear pre-spliced allelic difference was abolished under hsp68 and inverted under midCMV after splicing (**Figure 5I**), whereas for rs117267156 a modest pre-spliced difference was substantially amplified (**Figure 5J**). This again argues for using both pre and post-splice libraries in parallel even for enhancer-focused studies - they allow the best test for allelic effects, while ruling out post-transcriptional confounds.

Sex contributed minimally to expression variance and did not interact with regulatory classification in either pre- or post-spliced *in vivo* libraries. This may reflect limited sexual dimorphism among the *de novo* variants tested here. Further, sex-specific effects may require additional cues such as hormonal exposure. Nonetheless, the improved reproducibility and sensitivity achieved with strong promoters and inclusion of post-spliced libraries position ISOMPRA to probe sex-by-genotype and gene-by-environment interactions (e.g., drug exposures) at the scale needed to resolve such effects in living tissue.

## METHODS

### Animals

All procedures involving animals were approved by the Institutional Animal Care and Use Committee (IACUC) at Washington University in St. Louis, MO. Veterinary care and housing was provided by the veterinarians and veterinary technicians of Washington University School of Medicine. Strains included CD1-IGS.

### Development of ISOMPRA Promoter Plasmids

To construct the ISOMPRA cloning vector, we adapted an MPRA library plasmid described previously, which has a minP promoter driving a chimeric β-globin/immunoglobulin intron in between the left and right halves of the coding sequence for the Crimson red fluorescent protein, an hGH transcriptional terminator, a T7 promoter site, and flanking AAV ITR sites. We also included a double-floxed sequence 3′ of the library insertion site, before the hGH transcriptional terminator, to allow for cell-type specific reverse transcription following Cre activation in future studies.

The promoters in this base plasmid design were swapped, from the original plasmid, with the CMV, PGK, SV40, SCP1, midCMV and hsp68 promoters through restriction enzyme cloning (**Supplementary Figure S1**). Synthetic double stranded gene blocks synthesized through Twist Biosciences for the PGK, SV40 and SCP1 promoters and PCR amplified products for the hsp68, CMV and midCMV promoters were flanked with MluI-HF and BamHI cut sites to allow for insertion. Final plasmid libraries for all libraries were sequenced to confirm representation of barcodes and elements.

### MPRA Library Design

MPRA library was described previously^8^ Briefly, it focused on de novo variants from cases and controls in the Simons Simplex Collection (SSC), prioritizing those with high predicted regulatory impact based on BPNet, a sequence-to-profile neural network trained on chromatin accessibility data^3,43^. Variants that overlapped transcription factor motifs and showed large predicted accessibility changes were selected. Both alleles of each variant were included, along with scrambled GC-matched controls and non prioritized variants. For each variant, 250 bp oligonucleotides containing 176 bp of genomic sequence centered on the SNP were synthesized. The full oligo pool was synthesized by Twist Bioscience.

### AAV9 Production

The plasmid versions of the CMV, PGK, SV40 and hsp68 promoter libraries were packaged into AAV9 by AAVnergene. HEK-293T cells were maintained in standard culture conditions (DMEM + 10% FBS + 1% P/S) as adherent monolayers or adapted to suspension culture in FreeStyle F17 medium supplemented with 4 mM GlutaMax. Cells were transfected with AAV plasmids using PEImax or FectoVIR according to manufacturer protocols. Transfected cells were harvested 48-72 hours post-transfection. For AAV production, crude viral lysates were generated by freeze-thaw lysis and sonication, then clarified by centrifugation. Viral vectors were purified via cesium chloride gradient ultracentrifugation (one or two rounds). Vector titers were quantified by digital droplet PCR (ddPCR) or quantitative PCR (qPCR) using transgene-specific primers following DNase I treatment to eliminate unpackaged plasmid DNA and proteinase K digestion to remove capsid proteins. Titers were calculated against a linearized plasmid standard curve and normalized to an AAV9 reference standard (AAVnerGene, DJ001001) included in each production batch. Final AAV9 libraries for all libraries were sequenced to confirm representation of barcodes and elements. Titers used here in our experiments ranged from 3.5-5 x 10¹³ vg/ml, however injections were all diluted to 1×10¹³ vg/ml.

### MPRA *In Cellulo* Methods

HEK293 cells and N2A Mouse Neuroblastoma cells for each condition were grown in 6 well plates in a medium consisting of vacuum-filter sterilized EMEM with 10% Fetal Bovine Serum and 1% Pen/Strep. For transfection, cells were plated at a density of 0.75 x10⁶ cells/well in a 6 well plate. 24 hours after plating, cells were aspirated of antibiotic media, and plate transfected in antibiotic-free medium with mixtures of 2.5µg plasmid with polyethylenimine (PEI) at a DNA:PEI ratio of 1:4. Each MPRA library (8 various promoters) was individually transfected across n=6 replicates. 20 hours post transfection, medium was replaced with antibiotic containing medium and refreshed every 24 hours post. Forty-eight hours after transfection, cells were imaged at 10X on a Leica Thunder imager using LAS X software, then cells were lysed using Trizol reagent and stored at -80°C until all samples were collected for RNA extraction.

### In Vivo Methods

P1 intracortical injections of viral library were performed bilaterally resulting in three injections of 1 µL at 1e13vg/mL in each hemicortex, manually with a 1700 Hamilton syringe, as described previously^8^. At P15 pups were anesthetized and decapitated, and the cortex was dissected away from surrounding structures in the forebrain, keeping each cortex separate as a biological replicate, resulting in n=14-18 individual samples per AAV. The cortical tissue was flash frozen by placing it in a microcentrifuge tube on dry ice and then stored at -80°C overnight to aid in homogenization, and then underwent a nuclei isolation as previously described^8^ to enrich pre-splicing RNA.

### RNA Extraction and Purification Methods

RNA extraction and purification was performed with the Zymo Clean and Concentrator - 5 kit (Zymo, CA USA), with simultaneous purification for each condition. The Trizol samples were removed from -80°C and brought to room temperature for 10-15 minutes. Once thawed, 20% volume of chloroform (200µL) was added to each sample and shaken by hand for 30 seconds and then allowed to stand for 5 minutes at RT. Tubes were then spun at 12,000 x g for 20 minutes at 4°C. Following the spin, 400-600µL of the supernatant was collected from each sample and mixed thoroughly with equal volume of 100% ethanol. The chloroform/ethanol mixture was then applied to the kit columns as per manufacturer instructions. Following the kit, eluted RNA was treated with a Turbo DNA-free kit (Ambion #AM1907, Austin, TX, USA) to remove any residual plasmid to prevent DNA contamination reads during sequencing.

### qPCR Methods

Reverse transcription was carried out in 20 µL reactions using the qScript cDNA SuperMix (Quanta Biosciences), which includes a 5× buffer containing both random hexamer and oligo(dT) primers. Each reaction contained 250 ng of total RNA. Reverse transcription was performed at 25 °C for 5 min, followed by 42 °C for 30 min and 85 °C for 5 min, after which samples were placed on ice. The resulting cDNA was diluted with 30 µL of nuclease-free water (final volume = 50 µL) and used as template for quantitative PCR (qPCR).

qPCR reactions (10 µL total volume; technical triplicates per sample-gene pair) were prepared with SYBR Green 2× Master Mix (Thermo Fisher Scientific) and contained 4 µL of diluted cDNA, 0.5 µL of each primer (forward and reverse), and 5 µL of qPCR master mix. Amplifications were performed on a QuantStudio 6 system for 40 cycles of 95 °C for 15 s and 63 °C for 30 s, followed by a melt-curve analysis.

Data quality was verified by (i) confirming single, high-temperature melt-curve peaks (> 80 °C) consistent with specific amplification and (ii) identifying outlier wells with threshold-cycle (CT) values differing by ≥1 cycle from the remaining technical replicates for the same sample-gene combination. Only reactions with at least two technical replicates in close agreement (CT values within 0.5) were included in downstream analyses. For relative quantification, CT values for each target were normalized to the mean CT of the internal control gene, β-actin (Actb), calculated from technical replicates. Primer sequences used for qPCR are provided in Supplementary Table S1.

### Immunofluorescence Methods

Brains not isolated for RNA analysis were perfused via intracardiac perfusion, removed and fixed in paraformaldehyde in PBS (4%) for 24 hours followed by serial sucrose in PBS solutions (15%, 30%) for 24 hours each. Following sucrose, brains were embedded in OCT (Sakura, Torrence CA) and sectioned at 35µm using a Leica CM1950 cryostat (Buffalo Grove, IL) and processed for immunofluorescence as free-floating sections.

To characterize AAV9 delivery and promoter activity, sections were incubated in 1x PBS with 5% normal donkey serum and primary antibodies: rabbit anti-RFP (1:500, Rockland, 600-401-379), guinea pig anti-S100B (1:500), and mouse anti-NeuN (1:250). Slices incubated in primary antibodies overnight at room temperature on a horizontal mixer, were rinsed three times in PBS, followed by 45 minutes of incubation in 1x PBS with 5% normal donkey serum and 1:1000 each of Alexa Fluor 488 donkey-anti-guinea pig, Alexa Fluor 568 donkey anti-rabbit, and Alexa Fluor 647 anti-mouse. Sections were rinsed again with 1x PBS, then incubated for 5 minutes in PBS with 1:20,000 DAPI for nuclear fluorescence, rinsed once more with 1x PBS, then mounted onto slides with application of Prolong Gold, followed by nail polishing of cover slips into place. Slides were stored in a foil-covered box at 4°C until imaged on the Leica Thunder imager using LAS X software at 20x and 40X resolution. “No primary” and non-injected controls were done to indicate and ensure staining was specific to primary antibody targets. Multi-channel whole brain imaging was performed at 20X using the Leica Thunder imager and LAS X navigator software.

Image editing was performed using ImageJ software and only included re-scaling of resolution, brightness/contrast adjustments, and cropping. Fluorescent images were merged using ImageJ.

### Immunofluorescence QuantificationMethods

Imaging parameters, including illumination intensity, detector gain, and exposure settings, were held constant across all images within a staining group to enable direct comparison of fluorescence intensity between promoter conditions. Because the comparison of interest is between promoters rather than between markers, all five promoter conditions (minP, SV40, hsp68, CMV, PGK) were imaged under identical settings within each staining batch.

Quantitative image analysis was performed using QuPath (v0.5.x). Cell detection was performed using the DAPI channel to segment nuclei, and fluorescence intensity features were extracted for each cell across all channels. Cells were classified as RFP⁺ (reporter-expressing), NeuN⁺ (neurons), or S100β⁺ (astrocytes) using single-measurement intensity thresholds. Thresholds were determined empirically based on inspection of intensity distributions and measurement maps, and were validated by visual comparison to raw fluorescence images; “no primary” and non-injected sections were used to confirm that thresholds excluded background signal. Classifiers were saved and applied consistently across all samples and promoter conditions.

Individual classifiers were combined into a composite classifier to enable multi-label classification of each cell, generating all combinations of RFP, NeuN and S100β expression. The composite classifier was applied uniformly across all images. Reporter cell-type specificity was then quantified as the fraction of all DAPI⁺ detections that were RFP⁺NeuN⁺ (neurons) or RFP⁺S100β⁺ (astrocytes), such that values are comparable across promoters despite differences in overall transduction. Detection measurements and classification outputs were exported for downstream analysis in R.

### Targeted Sequencing of MPRA RNA and Input DNA Plasmid

An equal amount of RNA (5µg) from each sample was prepared for sequencing by targeted cDNA synthesis using a primer against the distal 3′UTR region of the MPRA plasmid sequence (**Supplementary Table S1**). Simultaneously, cDNA and input plasmid was subjected to PCR to amplify the barcoded region of the RNA/DNA, and then PCR’d again for addition of sequencing adapters and sample indices for sequencing (**Supplementary Table S1**). In parallel, no-reverse-transcriptase controls utilizing sample RNA were co-prepared for both experiments. These did not generate detectable products, indicating sequencing amplicons generated from RNA samples were not contaminated by remaining plasmid or AAV DNA. Samples were sequenced to an average depth of ∼5.6 million reads for each ISOMPRA library.

### Sequencing Data Processing and Generating Counts

Barcode counts were generated per sample by exact-match alignment of reads to the library reference, producing one count per regulatory element per sample. Counts of zero were treated as missing. Counts were merged across samples by element identifier and split by promoter; within each promoter, elements with a missing value in any biological replicate or in the corresponding viral DNA library were removed, so that every element retained for analysis was measured in all replicates of that promoter. Counts were then normalised within each sequencing library using the Trimmed Mean of M-values (TMM) method implemented in edgeR to generate counts per million (CPM). Viral DNA libraries were aggregated across preparations by summation prior to CPM normalisation and used as a common denominator for all RNA replicates of the same promoter.

For each element in each biological replicate, activity was computed as log₂(RNA CPM / DNA CPM), where the DNA denominator was the aggregated viral library for that promoter. No barcode-level aggregation was applied, since each regulatory element served as its own barcode. Elements with non-finite values after log transformation were dropped at this step.

## Statistical Analysis of Counts

All analyses were performed in R version 4.5.3. Unless stated otherwise, p-values were adjusted for multiple testing using the Benjamini–Hochberg (BH) procedure within each analysis family, and hits were called at FDR < 0.1. Bonferroni-adjusted p-values were computed in parallel and are reported in the supplementary tables. All tests were two-sided.

### Reproducibility and sample-level structure

Sample-to-sample similarity was assessed by Spearman correlation of element-level CPM and of log₂(RNA/DNA) activity, computed with *cor.test()* on pairwise-complete observations. Within-promoter reproducibility is the mean of all pairwise correlations between biological replicates of the same promoter, excluding self-comparisons; between-promoter similarity is the mean of all pairwise correlations between replicates of different promoters. Correlation matrices were visualised as heatmaps with samples ordered manually by promoter and sex rather than by clustering, so that block structure reflects the experimental design. Principal component analysis and multidimensional scaling on the same matrices were used as exploratory checks for batch structure.

### Enhancer and repressor classification

Reference elements were compared against the pooled distribution of all shuffled control sequences within the same promoter using two-sided Welch’s t-tests, applied element-wise. The reported effect size is the difference in mean log₂(RNA/DNA) between the reference element and the pooled shuffled controls. Elements were classified as enhancers when log₂FC > log₂(1.25) and FDR < 0.1, and as repressors when log₂FC < log₂(0.75) and FDR < 0.1; all other elements were classified as non-significant. Both the FDR and the fold-change criterion must be met for an element to be called significant.

### Element × Promoter interaction testing

Element activity was expressed as log₂ fold change relative to the mean of shuffled control elements, computed within each promoter, cell type and biological replicate separately. Because this subtracts the promoter-specific baseline within replicate, a per-element test of activity against promoter is equivalent to the Element × Promoter interaction contrast for that element. Promoter dependence was tested per element by Welch’s one-way heteroscedastic test (oneway.test, var.equal = FALSE), with promoters contributing fewer than two replicates for that element excluded. Welch’s test was used in preference to pooled-variance ANOVA because per-element variance differed between the strongest and weakest promoters, which inflates the type I error rate of the pooled F test under unequal group sizes. P-values were adjusted across elements by the Benjamini–Hochberg procedure. The omnibus test establishes that an element’s activity differs across promoters but does not identify which promoters differ. Claims concerning a specific pair, in particular that an element acts as an enhancer under one promoter and a repressor under another, were therefore additionally gated on a directed pairwise contrast between exactly those two promoters (Welch’s t-test, BH-adjusted within each element’s family of pairwise comparisons). Direction was always taken from the test against shuffled controls, never from the sign of a point estimate.

An element was classified as switching only when it was a significant enhancer under at least one promoter, a significant repressor under at least one other, and the pairwise contrast between those promoters was itself significant. Because this requires two independently significant calls, the switching category is conservative with respect to weak promoters: minP’s minimum detectable effect means it rarely contributes a significant call in either direction, so reversals involving minP are systematically under-detected and the reported count should be read as a lower bound.

### Variance decomposition

Variance explained by experimental factors was computed element-wise on reference-allele measurements by linear models fitted with *lm(): Expression ∼ Promoter + Sex in vivo*, and *Expression ∼ Promoter + SpliceStatus + CellType in cellulo*. Sums of squares from the ANOVA table for each term were expressed as a percentage of the total sum of squares for that element. Reference levels were set to minP (Promoter), F (Sex), HEK (CellType) and Pre (SpliceStatus). Analysis was restricted to elements with greater than 50% of total variance explained by the model, and regression coefficients with p ≥ 0.1 were set to zero prior to visualisation. Differences in variance explained between factors were assessed by pairwise t-tests with Bonferroni correction. Effects were visualised as jitter plots with per-factor medians, and as hierarchically clustered heatmaps of per-element coefficients using Euclidean distance with a symmetric colour scale centred at zero.

### Allelic effects

Allelic effects were estimated element-wise using linear models of the form *Expression ∼ Allele*, with Allele releveled so that the reference allele is the baseline; the effect size and p-value were taken from the Allele coefficient. Elements with fewer than two observations of either allele were excluded. Splice-status interactions were tested as *Expression ∼ Allele × SpliceStatus* and sex interactions as *Expression ∼ Allele × Sex*, with effect sizes and p-values extracted separately for the allele main effect, the second main effect, and the interaction term. A three-way model, *Expression ∼ Allele × Promoter × Sex*, was additionally fitted where stated; the expected coefficient structure was determined from a saturated design matrix so that all interaction terms were captured consistently across elements with differing factor-level representation. Variants were classified by the consistency of their allelic effect across promoters as consistently increased or decreased, intermittently increased or decreased (significant under at least one but not all promoters), or consistently non-significant. Concordance of allelic effects between promoters, irrespective of significance, was assessed by pairwise Spearman correlation of log₂ fold changes.

### Measurement precision

Per-element precision was summarised as the standard deviation of log₂(RNA/DNA) across biological replicates, computed separately for each element within each promoter and restricted to elements measured in at least two replicates. The per-promoter precision statistic (σ) used in all power calculations is the median of these per-element standard deviations; the interquartile range of the per-element distribution is reported alongside to bound the estimate.

### Power and minimum detectable effect

Statistical power was computed for a one-sample t-test on mean log₂ fold change, evaluated against the non-central t distribution rather than a normal approximation, so that uncertainty in the estimated standard deviation at small replicate numbers is properly accounted for. For n replicates per group, a true effect δ in log₂ units, and a between-replicate standard deviation σ, the non-centrality parameter is √n · δ/σ, and power is the probability that |t| exceeds the two-sided critical value at n − 1 degrees of freedom.

Because elements are tested in parallel and hits are called under BH control, no individual element faces an uncorrected α of 0.05. Power was therefore evaluated at the per-test threshold an element must clear within the library, approximated as α = FDR × π₁, where π₁ is the expected fraction of tested elements carrying a true effect. Setting FDR = 0.10 and π₁ = 0.10 gives α = 0.01, and this value was used for all reported power and sample-size estimates.

Allelic effects were expressed as fold changes from 1.2× to 2.0× and converted to log₂ units (δ = log₂ k) to match the scale of σ. The required sample size is the smallest integer n reaching 80% power, found by searching upward from n = 2; a floor of n = 2 was imposed because a single replicate provides no within-group variance against which to test. Values not reached by n = 500 are reported as “>500” rather than extrapolated. The minimum detectable effect at a given n is the inverse of the same calculation, obtained by root-finding on the non-central t power function, and is reported in log₂ units (converted as 2^x for fold change). Because the median element is not every element, required sample sizes were additionally computed at the 25th and 75th percentiles of the per-element σ distribution.

### Group comparisons of effect-size distributions

Distributions of effect sizes across promoters were compared using Kruskal–Wallis rank sum tests, complemented by one-way ANOVA to assess sensitivity to distributional assumptions. Post-hoc pairwise comparisons between promoters used Wilcoxon rank-sum tests with BH correction, with Dunn’s test performed as a formal post-hoc to the Kruskal–Wallis test, also BH-adjusted. All pairwise promoter comparisons were evaluated (21 comparisons across seven promoters *in cellulo*; 10 across five promoters *in vivo*). Results were visualised as violin plots overlaid with boxplots and means, with significance annotated using the ggpubr package.

## Data availability

Original ISOMPRA Plasmid (JD599) can be accessed via Addgene (https://www.addgene.org/259166/)/. Plasmids generated in this study will be deposited to Addgene (https://www.addgene.org/Joseph_Dougherty/) and are available upon request from authors. The data generated in this study will be submitted to NCBI Gene Expression Omnibus but can be made available upon request.

## Code availability

The analysis pipeline will be deposited in the GitHub repository (https://github.com/Dougherty-Lab).

## Acknowledgments

We would like to thank Kelli McFarland-White, Rebecca Chase, Alyssa Noren, and Sarah Koester for their help and thoughtful suggestions during the preparation of this manuscript. The work here is supported by the NIH (R01MH116999, P50HD103525), and the Simons (SFARI 734069) and Roderick T. Wong Foundations.

## Author Contributions

Conceptualization: DS, JDD. Methodology: DS. Software: DS. Formal analysis: DS. Investigation: DS, OH. Data Curation: DS, OH. Writing – Original Draft: DS, JDD. Writing – Review & Editing: DS, JDD. Visualization: DS. Supervision: JDD. Funding acquisition: JDD.

## Notes

### Competing Interest Statement

The authors have declared no competing interest.

## References

1. Maurano, M.T., Humbert, R., Rynes, E., Thurman, R.E., Haugen, E., Wang, H., Reynolds, A.P., Sandstrom, R., Qu, H., Brody, J., et al. (2012). Systematic Localization of Common Disease-Associated Variation in Regulatory DNA. Science 337, 1190–1195. 10.1126/science.1222794.

2. Grove, J., Ripke, S., Als, T.D., Mattheisen, M., Walters, R.K., Won, H., Pallesen, J., Agerbo, E., Andreassen, O.A., Anney, R., et al. (2019). Identification of common genetic risk variants for autism spectrum disorder. Nat Genet 51, 431–444. 10.1038/s41588-019-0344-8.

3. Trevino, A.E., Müller, F., Andersen, J., Sundaram, L., Kathiria, A., Shcherbina, A., Farh, K., Chang, H.Y., Pașca, A.M., Kundaje, A., et al. (2021). Chromatin and gene-regulatory dynamics of the developing human cerebral cortex at single-cell resolution. Cell 184, 5053–5069.e23. 10.1016/j.cell.2021.07.039.

4. Mulvey, B., Lagunas, T., and Dougherty, J.D. (2020). Massively Parallel Reporter Assays: Defining Functional Psychiatric Genetic Variants Across Biological Contexts. Biol. Psychiatry. 10.1016/j.biopsych.2020.06.011.

5. Selmanovic, D., and Dougherty, J.D. (2026). Challenges and opportunities in adapting high-throughput functional assays for in vivo neuroscience. Trends in Neurosciences 49, 217–232. 10.1016/j.tins.2026.01.008.

6. Arnold, C.D., Gerlach, D., Stelzer, C., Boryń, Ł.M., Rath, M., and Stark, A. (2013). Genome-Wide Quantitative Enhancer Activity Maps Identified by STARR-seq. Science 339, 1074–1077. 10.1126/science.1232542.

7. Cottrell, K.A., Chaudhari, H.G., Cohen, B.A., and Djuranovic, S. (2018). PTRE-seq reveals mechanism and interactions of RNA binding proteins and miRNAs. Nat Commun 9, 301. 10.1038/s41467-017-02745-0.

8. Fischer, A.D., Selmanovic, D., Florian, C.P., Lagunas, T., Plassmeyer, S.P., Habib, O., Meyer, L., Chase, R., and Dougherty, J.D. (2026). ISOMPRA enables the disambiguation of transcriptional and post-transcriptional effects of genetic variants. Nat Methods, 1–14. 10.1038/s41592-026-03302-8.

9. Lagunas, T., Plassmeyer, S.P., Fischer, A.D., Friedman, R.Z., Rieger, M.A., Selmanovic, D., Sarafinovska, S., Sol, Y.K., Kasper, M.J., Fass, S.B., et al. (2023). A Cre-dependent massively parallel reporter assay allows for cell-type specific assessment of the functional effects of non-coding elements in vivo. Commun Biol 6, 1–14. 10.1038/s42003-023-05483-w.

10. Agarwal, V., Inoue, F., Schubach, M., Penzar, D., Martin, B.K., Dash, P.M., Keukeleire, P., Zhang, Z., Sohota, A., Zhao, J., et al. (2025). Massively parallel characterization of transcriptional regulatory elements. Nature 639, 411–420. 10.1038/s41586-024-08430-9.

11. Bose, M., Tovar, A., Kyono, Y., Varshney, A., Kitzman, J.O., and Parker, S.C.J. (2025). Massively parallel reporter assay reveals promoter-, position-, and strand-specific effects in transcription start sites. Preprint at Genomics, 10.1101/2025.10.13.659964.

12. Inoue, F., Kreimer, A., Ashuach, T., Ahituv, N., and Yosef, N. (2019). Identification and Massively Parallel Characterization of Regulatory Elements Driving Neural Induction. Cell Stem Cell 25, 713–727.e10. 10.1016/j.stem.2019.09.010.

13. Gordon, M.G., Inoue, F., Martin, B., Schubach, M., Agarwal, V., Whalen, S., Feng, S., Zhao, J., Ashuach, T., Ziffra, R., et al. (2020). lentiMPRA and MPRAflow for high-throughput functional characterization of gene regulatory elements. Nature Protocols, 1–28. 10.1038/s41596-020-0333-5.

14. Klein, J.C., Agarwal, V., Inoue, F., Keith, A., Martin, B., Kircher, M., Ahituv, N., and Shendure, J. (2020). A systematic evaluation of the design and context dependencies of massively parallel reporter assays. Nat Methods 17, 1083–1091. 10.1038/s41592-020-0965-y.

15. Melnikov, A., Murugan, A., Zhang, X., Tesileanu, T., Wang, L., Rogov, P., Feizi, S., Gnirke, A., Callan, C.G., Kinney, J.B., et al. (2012). Systematic dissection and optimization of inducible enhancers in human cells using a massively parallel reporter assay. Nat Biotechnol 30, 271–277. 10.1038/nbt.2137.

16. Tewhey, R., Kotliar, D., Park, D.S., Liu, B., Winnicki, S., Reilly, S.K., Andersen, K.G., Mikkelsen, T.S., Lander, E.S., Schaffner, S.F., et al. (2016). Direct Identification of Hundreds of Expression-Modulating Variants using a Multiplexed Reporter Assay. Cell 165, 1519–1529. 10.1016/j.cell.2016.04.027.

17. Hunker, A.C., Mich, J.K., Taskin, N., Torkelson, A., Cardenas, T., Lalanne, J.-B., Mahoney, J.T., Bertagnolli, D., Chakka, A.B., Chakrabarty, R., et al. (2026). Technical and biological sources of noise confound multiplexed enhancer AAV screening. Nat Commun 17, 3738. 10.1038/s41467-026-72147-8.

18. Zhao, X., Song, L., Yang, A., Zhang, Z., Zhang, J., Yang, Y.T., and Zhao, X.-M. (2023). Prioritizing genes associated with brain disorders by leveraging enhancer-promoter interactions in diverse neural cells and tissues. Genome Med 15, 56. 10.1186/s13073-023-01210-6.

19. Zhao, S., Hong, C.K.Y., Myers, C.A., Granas, D.M., White, M.A., Corbo, J.C., and Cohen, B.A. (2023). A single-cell massively parallel reporter assay detects cell-type-specific gene regulation. Nat Genet 55, 346–354. 10.1038/s41588-022-01278-7.

20. Rühle, J., Frömel, R., Martinez, A.B., Szu-Tu, C., Bowness, J., and Velten, L. (2026). Lentiviral single-cell MPRA of synthetic enhancers reveals motif affinity-based encoding of cell state specificity. Genome Biol 27, 308. 10.1186/s13059-026-04186-9.

21. Lalanne, J.-B., Regalado, S.G., Domcke, S., Calderon, D., Martin, B.K., Li, X., Li, T., Suiter, C.C., Lee, C., Trapnell, C., et al. (2024). Multiplex profiling of developmental cis-regulatory elements with quantitative single-cell expression reporters. Nat Methods 21, 983–993. 10.1038/s41592-024-02260-3.

22. Chan, Y.-C., Kienle, E., Oti, M., Di Liddo, A., Mendez-Lago, M., Aschauer, D.F., Peter, M., Pagani, M., Arnold, C., Vonderheit, A., et al. (2023). An unbiased AAV-STARR-seq screen revealing the enhancer activity map of genomic regions in the mouse brain in vivo. Sci Rep 13, 6745. 10.1038/s41598-023-33448-w.

23. Plassmeyer, S.P., Florian, C.P., Chase, R., Kasper, M.J., Mueller, S., Liu, Y., McFarland White, K., Sierra-Cortez, L., Fischer, A.D., Jungers, C.F., et al. (2025). Approaches for identification of 5’ UTR mutations impacting translation and protein production from neurodevelopmental disorder genes. Cell Rep Methods 5, 101247. 10.1016/j.crmeth.2025.101247.

24. Lambert, J.T., Su-Feher, L., Cichewicz, K., Warren, T.L., Zdilar, I., Wang, Y., Lim, K.J., Haigh, J.L., Morse, S.J., Canales, C.P., et al. (2021). Parallel functional testing identifies enhancers active in early postnatal mouse brain. eLife 10, e69479. 10.7554/eLife.69479.

25. Mikl, M., Eletto, D., Lee, M., Lafzi, A., Mhamedi, F., Sain, S.B., Handler, K., and Moor, A.E. (2021). A massively parallel reporter assay reveals focused and broadly encoded RNA localization signals in neurons. bioRxiv, 2021.04.27.441590. 10.1101/2021.04.27.441590.

26. Kosicki, M., Laboy Cintrón, D., Keukeleire, P., Schubach, M., Page, N.F., Georgakopoulos-Soares, I., Akiyama, J.A., Plajzer-Frick, I., Novak, C.S., Kato, M., et al. (2025). Massively parallel reporter assays and mouse transgenic assays provide correlated and complementary information about neuronal enhancer activity. Nat Commun 16, 4786. 10.1038/s41467-025-60064-1.

27. Mulvey, B., Selmanovic, D., and Dougherty, J.D. (2023). Sex Significantly Impacts the Function of Major Depression–Linked Variants In Vivo. Biological Psychiatry 94, 466–478. 10.1016/j.biopsych.2023.02.009.

28. Myint, L., Avramopoulos, D.G., Goff, L.A., and Hansen, K.D. (2019). Linear models enable powerful differential activity analysis in massively parallel reporter assays. BMC Genomics 20, 209. 10.1186/s12864-019-5556-x.

29. Martinez-Ara, M., Comoglio, F., Van Arensbergen, J., and Van Steensel, B. (2022). Systematic analysis of intrinsic enhancer-promoter compatibility in the mouse genome. Molecular Cell 82, 2519–2531.e6. 10.1016/j.molcel.2022.04.009.

30. Bergman, D.T., Jones, T.R., Liu, V., Ray, J., Jagoda, E., Siraj, L., Kang, H.Y., Nasser, J., Kane, M., Rios, A., et al. (2022). Compatibility rules of human enhancer and promoter sequences. Nature 607, 176–184. 10.1038/s41586-022-04877-w.

31. Nieuwenhuis, B., Haenzi, B., Hilton, S., Carnicer-Lombarte, A., Hobo, B., Verhaagen, J., and Fawcett, J.W. (2021). Optimization of adeno-associated viral vector-mediated transduction of the corticospinal tract: comparison of four promoters. Gene Ther 28, 56–74. 10.1038/s41434-020-0169-1.

32. Finneran, D.J., Njoku, I.P., Flores-Pazarin, D., Ranabothu, M.R., Nash, K.R., Morgan, D., and Gordon, M.N. (2021). Toward Development of Neuron Specific Transduction After Systemic Delivery of Viral Vectors. Front Neurol 12, 685802. 10.3389/fneur.2021.685802.

33. Fu, J.M., Satterstrom, F.K., Peng, M., Brand, H., Collins, R.L., Dong, S., Wamsley, B., Klei, L., Wang, L., Hao, S.P., et al. (2022). Rare coding variation provides insight into the genetic architecture and phenotypic context of autism. Nat Genet 54, 1320–1331. 10.1038/s41588-022-01104-0.

34. Trauernicht, M., Filipovska, T., Rastogi, C., and Van Steensel, B. (2024). Optimized reporters for multiplexed detection of transcription factor activity. Cell Systems 15, 1107–1122.e7. 10.1016/j.cels.2024.11.003.

35. Zahm, A.M., Owens, W.S., Himes, S.R., Fallon, B.S., Rondem, K.E., Gormick, A.N., Bloom, J.S., Kosuri, S., Chan, H., and English, J.G. (2024). A massively parallel reporter assay library to screen short synthetic promoters in mammalian cells. Nat Commun 15, 10353. 10.1038/s41467-024-54502-9.

36. Pang, B., and Snyder, M.P. (2020). Systematic identification of silencers in human cells. Nat Genet 52, 254–263. 10.1038/s41588-020-0578-5.

37. Doni Jayavelu, N., Jajodia, A., Mishra, A., and Hawkins, R.D. (2020). Candidate silencer elements for the human and mouse genomes. Nat Commun 11, 1061. 10.1038/s41467-020-14853-5.

38. Watakabe, A., Ohtsuka, M., Kinoshita, M., Takaji, M., Isa, K., Mizukami, H., Ozawa, K., Isa, T., and Yamamori, T. (2015). Comparative analyses of adeno-associated viral vector serotypes 1, 2, 5, 8 and 9 in marmoset, mouse and macaque cerebral cortex. Neuroscience Research 93, 144–157. 10.1016/j.neures.2014.09.002.

39. Jang, M.J., Coughlin, G.M., Jackson, C.R., Chen, X., Chuapoco, M.R., Vendemiatti, J.L., Wang, A.Z., and Gradinaru, V. (2023). Spatial transcriptomics for profiling the tropism of viral vectors in tissues. Nat Biotechnol 41, 1272–1286. 10.1038/s41587-022-01648-w.

40. Lee, S., McAfee, J.C., Lee, J., Gomez, A., Ledford, A.T., Clarke, D., Min, H., Gerstein, M.B., Boyle, A.P., Sullivan, P.F., et al. (2025). Massively parallel reporter assay investigates shared genetic variants of eight psychiatric disorders. Cell 188, 1409–1424.e21. 10.1016/j.cell.2024.12.022.

41. Mulvey, B., and Dougherty, J.D. (2021). Transcriptional-regulatory convergence across functional MDD risk variants identified by massively parallel reporter assays. Transl Psychiatry 11, 403. 10.1038/s41398-021-01493-6.

42. McAfee, J.C., Lee, S., Lee, J., Bell, J.L., Krupa, O., Davis, J., Insigne, K., Bond, M.L., Zhao, N., Boyle, A.P., et al. (2023). Systematic investigation of allelic regulatory activity of schizophrenia-associated common variants. Cell Genomics 3, 100404. 10.1016/j.xgen.2023.100404.

43. Avsec, Ž., Weilert, M., Shrikumar, A., Krueger, S., Alexandari, A., Dalal, K., Fropf, R., McAnany, C., Gagneur, J., Kundaje, A., et al. (2021). Base-resolution models of transcription-factor binding reveal soft motif syntax. Nat Genet 53, 354–366. 10.1038/s41588-021-00782-6.

