## Supplementary material for "Sensitivity of enhancer characterization depends on promoter usage *in cellulo* and *in vivo*": Supplentary Figures and Table

### SUPPLEMENTARY FIGURES

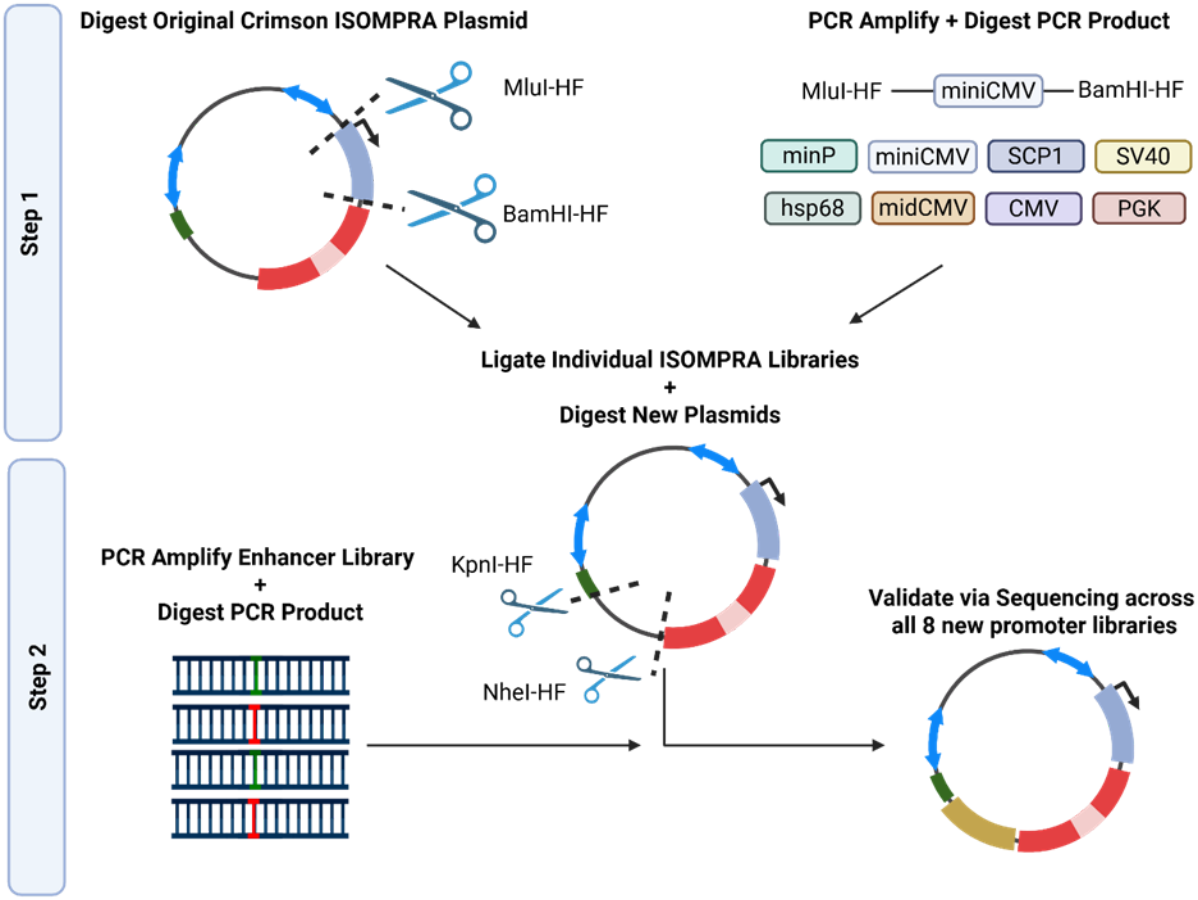


**Figure S1 Schematic Overview of ISOMPRA Promoter Plasmid Cloning Protocol**

**Step 1:** A set of alternative core promoters (including minP, miniCMV, SCP1, SV40, hsp68, midCMV, CMV, and PGK) were individually cloned upstream of the reporter cassette by excising the native promoter from the base plasmid and ligating in the replacement sequence. **Step 2:** Barcoded regulatory elements were synthesized as oligonucleotide pools and inserted downstream of each promoter to create final MPRA constructs.

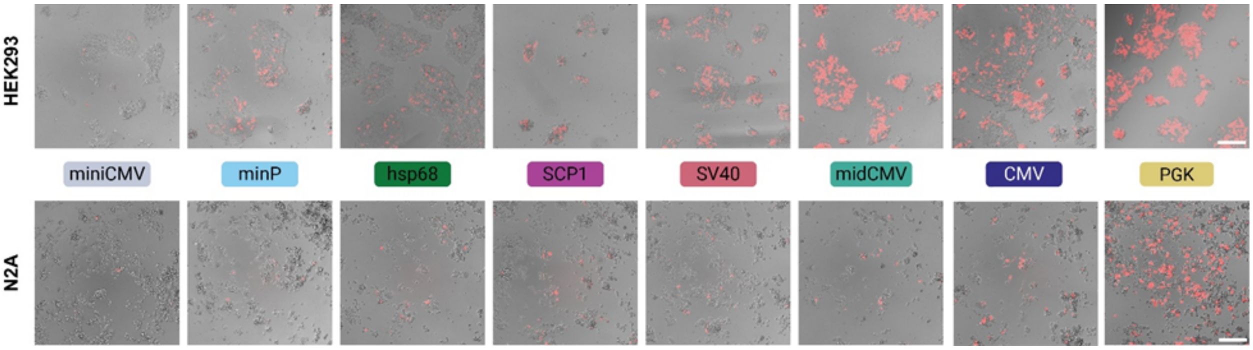


**Figure S2 *In Cellulo* Plate Reader Images of Cell Fluorescence**

Qualitative representative brightfield images overlayed with Crimson fluorescence from Leica Thunder microscope across all 8 promoter ISOMPRA libraries. Scale Bar = 250µm

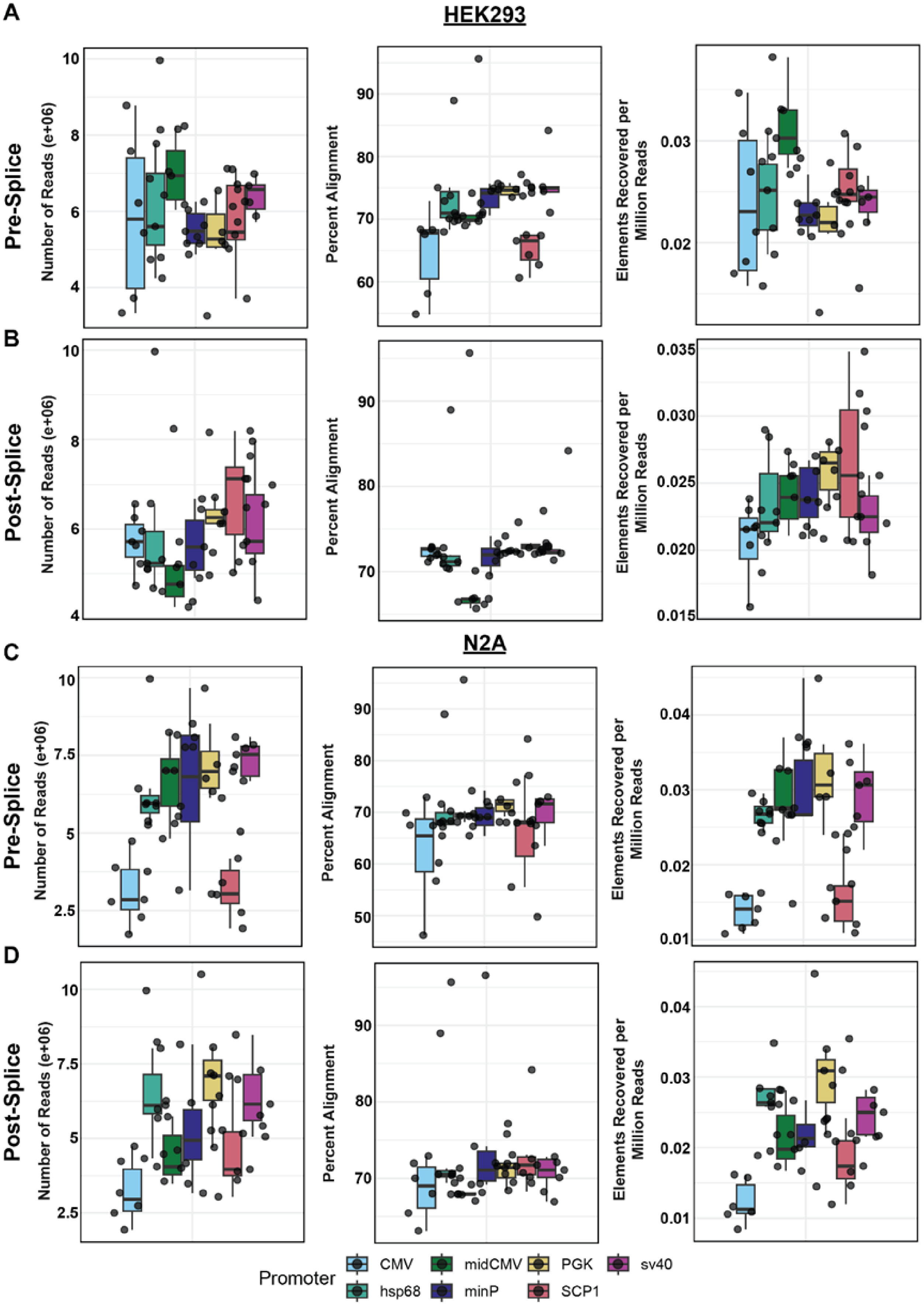


**Figure S3 *In cellulo* QC Metrics: (A–B)** Quality control distributions for HEK293 pre-splice (A) and post-splice (B) libraries across all seven promoters. Left panels show total number of reads obtained per sample; middle panels show alignment rates; right panels show number of elements recovered per million reads. **(C–D)** Corresponding QC metrics for N2A pre-splice (C) and post-splice (D) libraries. Left panels show total number of reads obtained per sample; middle panels show alignment rates; right panels show number of elements recovered per million reads.

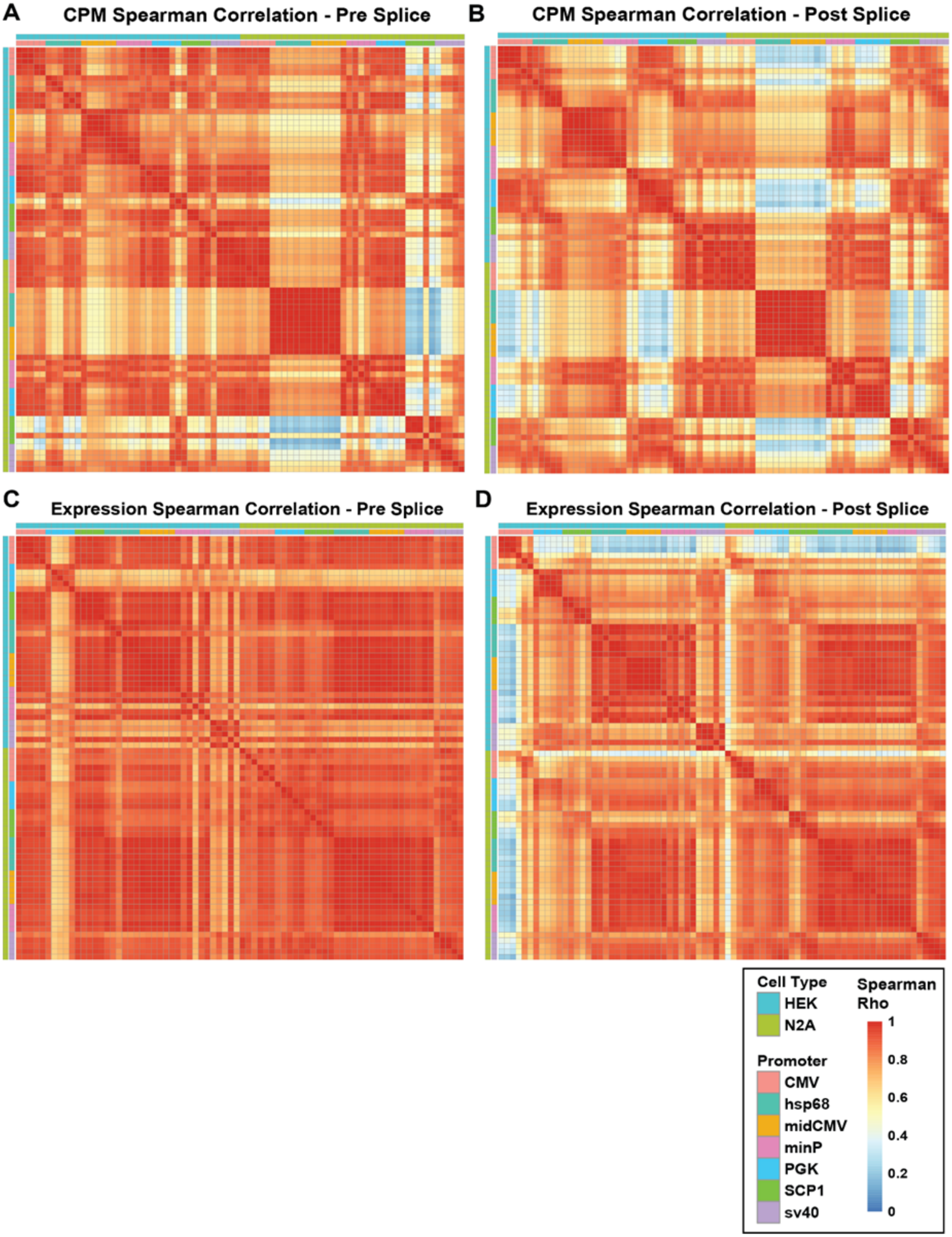


**Figure S4 *In cellulo* replicate by replicate Spearman correlation heatmaps (A-B)** Sample by sample CPM Spearman Correlation heatmap across all seven promoters for both pre-splice **(A)** and post-splice **(B)** samples. **(C-D)** Sample by sample Expression (log2RNA/DNA) Spearman Correlation heatmap across all seven promoters for both pre-splice **(C)** and post-splice **(D)** samples.

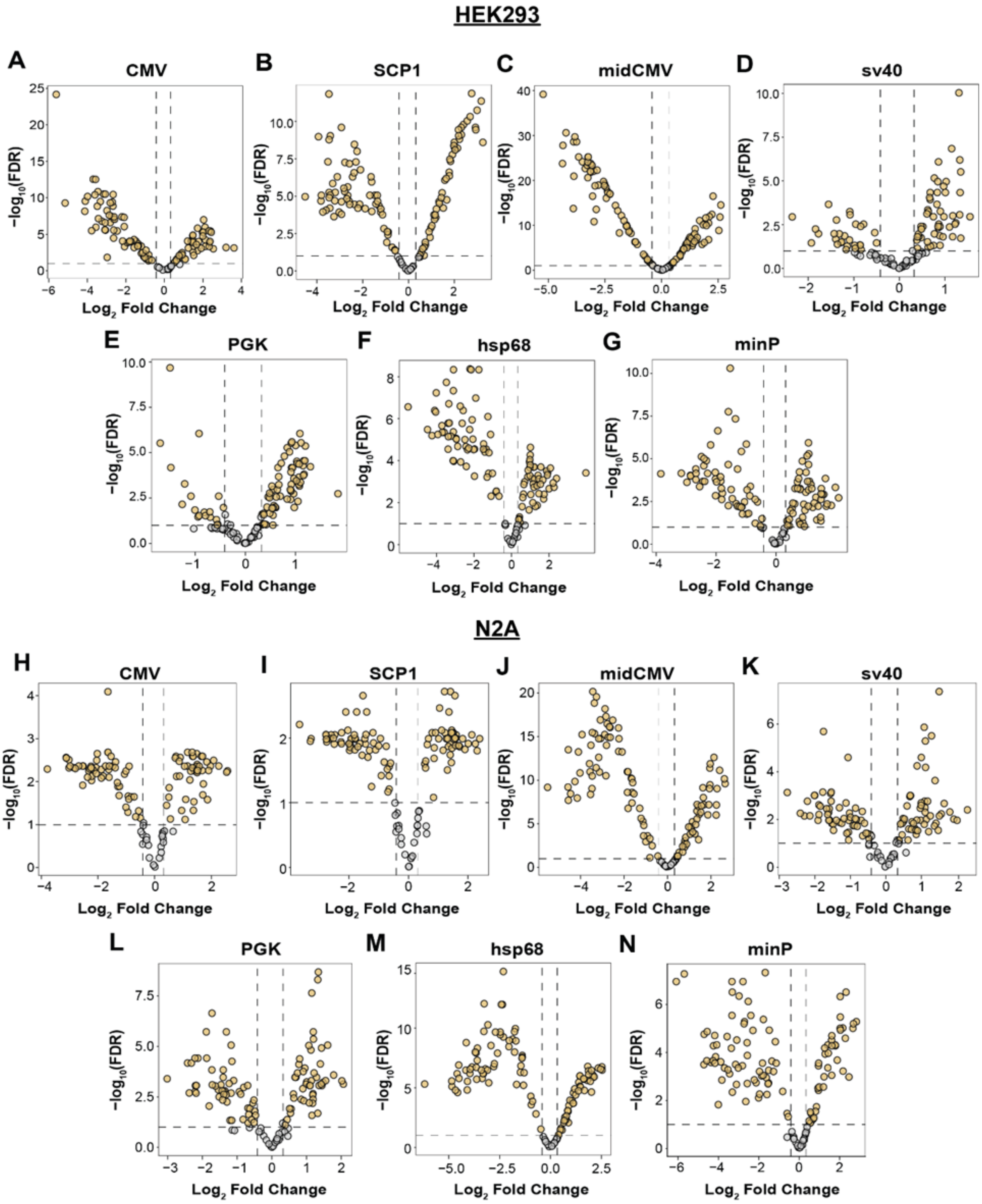



**Figure S5 Pre-Splice Volcano Plots of Enhancer/Repressor Identification across Promoters (A–G)** Pre-splicing volcano plots showing $\log_2$(fold change) versus $-\log_{10}$(FDR) for 127 candidate regulatory elements assayed in HEK293 cells across seven promoter backbones: **(A)** CMV, **(B)** SCP1, **(C)** midCMV, **(D)** SV40, **(E)** PGK, **(F)** hsp68, and **(G)** minP. Gold points represent significant enhancers or repressors (FDR < 0.1), and gray points represent nonsignificant elements. Vertical dashed lines mark $\log_2$FC = 0.75 and 1.25, and horizontal dashed lines indicate the significance threshold, FDR = 0.1 ($-\log_{10}$(FDR) = 1). **(H–N)** Corresponding volcano plots for N2A cells assayed with the same seven promoter backbones. **(H)** CMV, **(I)** SCP1, **(J)** midCMV, **(K)** SV40, **(L)** PGK, **(M)** hsp68, and **(N)** minP

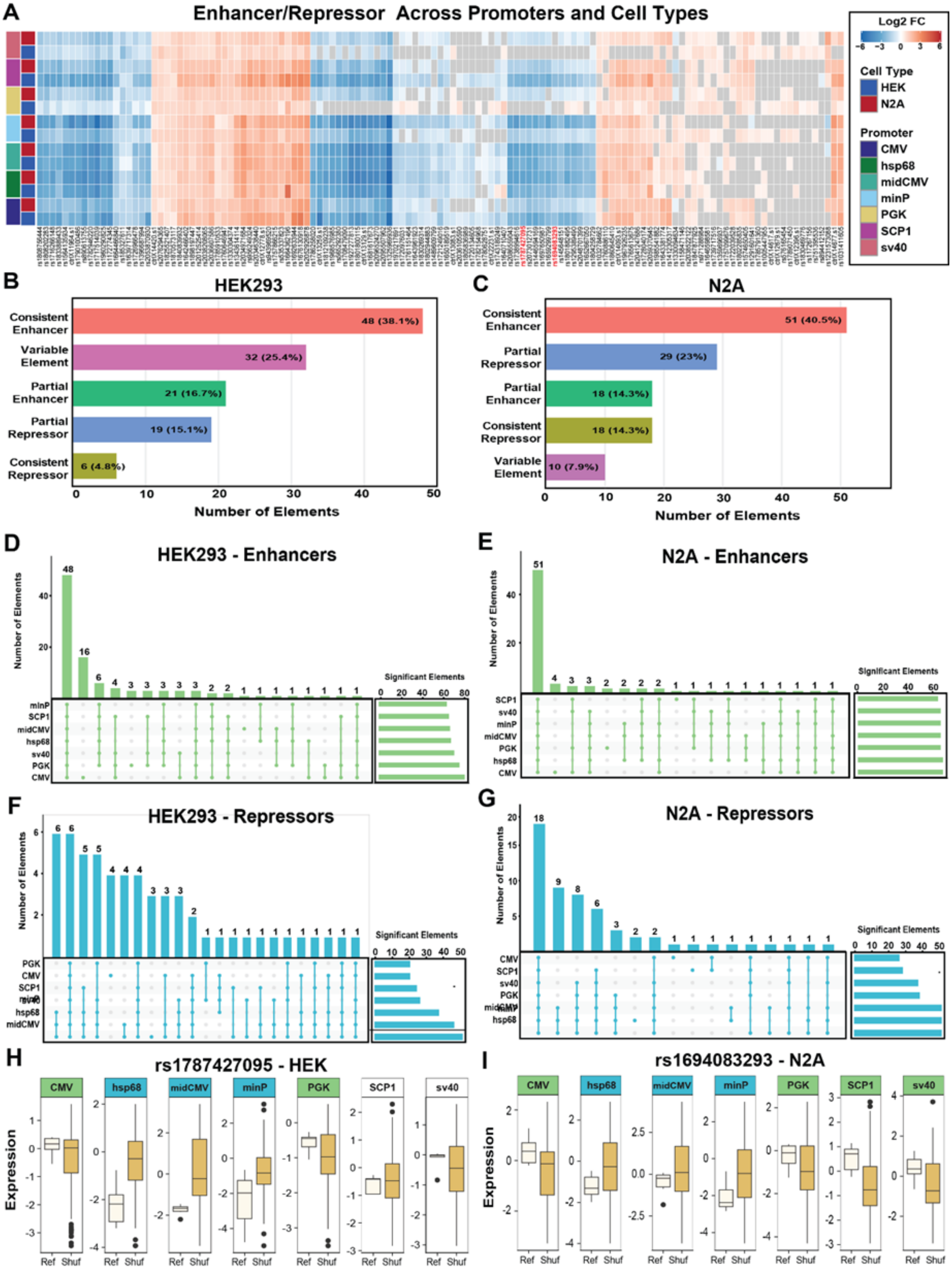



**Figure S6 Post-Splice Enhancer & Repressor Identification: (A)** Heatmap showing $\log_2$ fold-change (Reference vs. Shuffled) of regulatory element activity. Each column represents a single regulatory element (n=127), and each row represents activity across seven promoters (CMV, hsp68, midCMV, minP, PGK, SCP1, SV40) in HEK293 (blue) and N2A (red) cells. Heatmap blue coloring indicates repression (decreased expression relative to shuffled control), red indicates enhancement (increased expression), and grey indicates no significant change. **(B–C)** Classification of regulatory elements based on consistency of activity across all seven promoters in **(B)** HEK293 cells and **(C)** N2A Cells. Elements are categorized as consistent enhancers (significant activation across all promoters), intermittent enhancers (activation in subset of promoters), consistent repressors (significant repression across all promoters), intermittent repressors (repression in subset of promoters), variable elements (switching between enhancement and repression depending on promoter), or consistently non-significant (no detectable activity). **(D–E)** UpSet plots displaying the intersection of significant enhancer activity across promoters in **(D)** HEK cells and **(E)** N2A cells. Vertical bars on the left show the number of enhancers shared across specific promoter combinations, with connected dots indicating which promoters are included in each intersection set. Horizontal bars on the right ("Significant Elements") show the total number of significant enhancers identified by each individual promoter across all combinations. **(F–G)** UpSet plots of significant repressor activity across promoters in **(F)** HEK293 cells and **(G)** N2A cells. Vertical bars on the left show the number of enhancers shared across specific promoter combinations, with connected dots indicating which promoters are included in each intersection set. Horizontal bars on the right ("Significant Elements") show the total number of significant enhancers identified by each individual promoter across all combinations. **(H-I)** Representative boxplot for variable regulatory elements showing context-dependent switching between enhancement and repression for **(H)** rs1787427095 in HEK293 cells and **(I)** rs1694083293 in N2A cells. "Ref" (gray) indicates the reference genome sequence of each element, while "Shuf" (colored) indicates shuffled regulatory elements. Boxes represent median ± interquartile range (IQR); whiskers denote the full range of observed value; * indicate $FDR<0.1$.

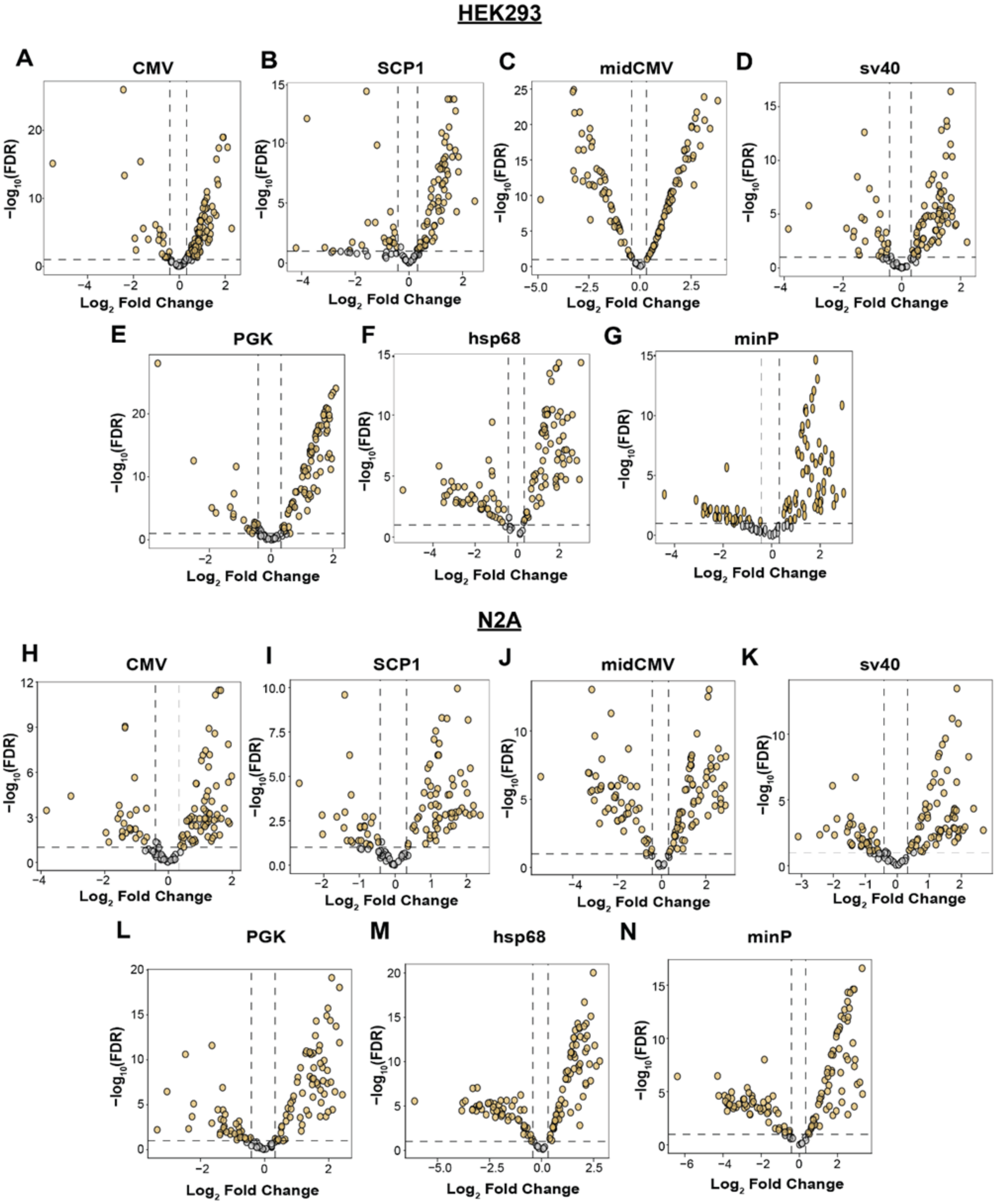


**Figure S7 Post-Splice Enhancer & Repressor Analysis across Promoters:** **(A–G)** Post-splicing volcano plots showing $\log_2$(fold change) versus $-\log_{10}$(FDR) for 127 candidate regulatory elements assayed in HEK293 cells across seven promoter backbones: **(A)** CMV, **(B)** SCP1, **(C)** midCMV, **(D)** SV40, **(E)** PGK, **(F)** hsp68, and **(G)** minP. Gold points represent significant enhancers or repressors (FDR < 0.1), and gray points represent nonsignificant elements. Vertical dashed lines mark $\log_2$FC = 0.75 and 1.25, and horizontal dashed lines indicate the significance threshold, FDR = 0.1 ($-\log_{10}$(FDR) = 1). **(H–N)** Corresponding volcano plots for N2A cells assayed with the same seven promoter backbones. **(H)** CMV, **(I)** SCP1, **(J)** midCMV, **(K)** SV40, **(L)** PGK, **(M)** hsp68, and **(N)** minP

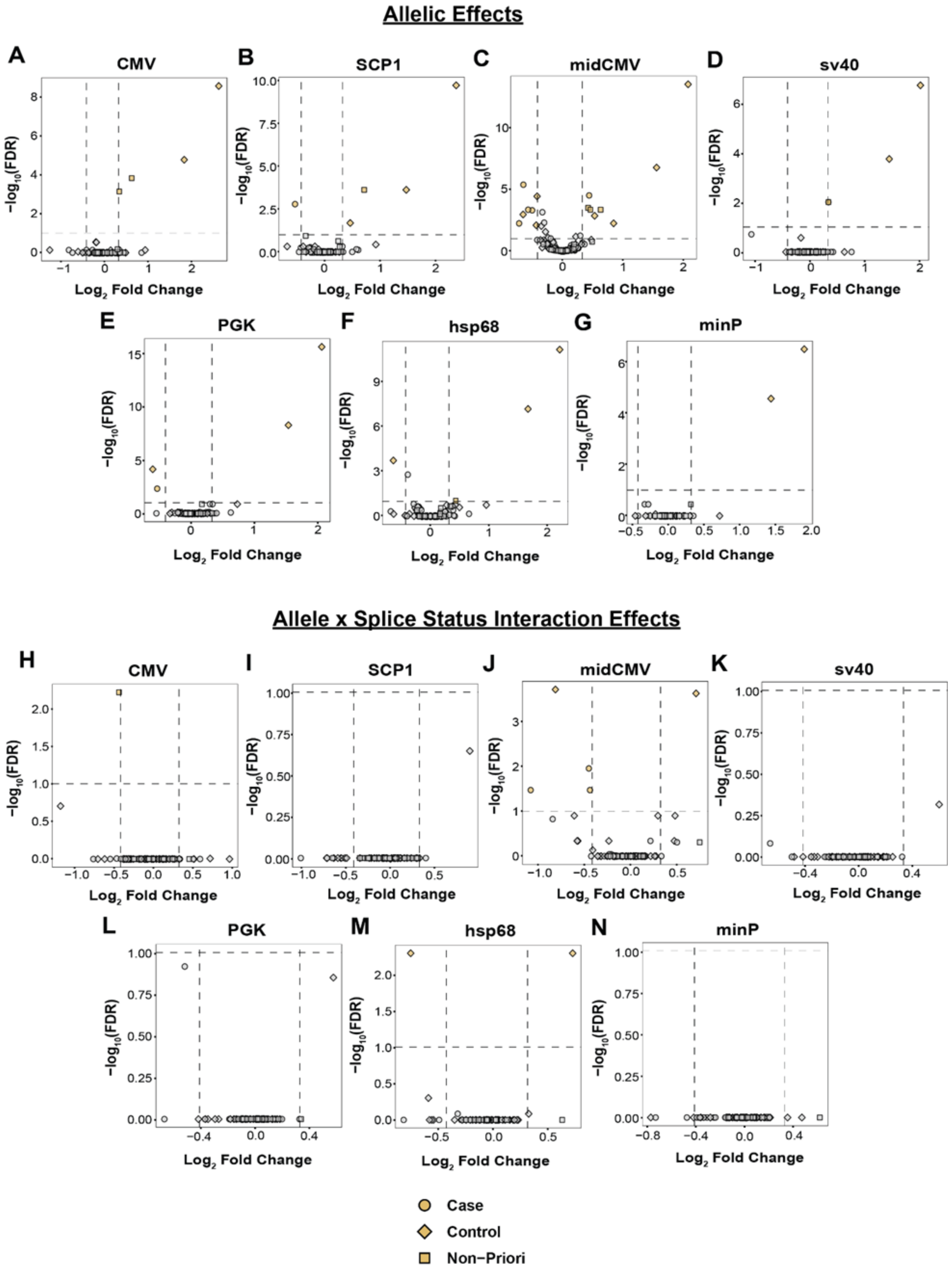



**Figure S8 Individual Volcano Plots from Allele Effects and Interaction Model: (A–G)** Allelic volcano plots showing $\log_2$(fold change) versus $-\log_{10}$(FDR) for 127 candidate regulatory elements assayed in HEK293 cells across seven promoter backbones: **(A)** CMV, **(B)** SCP1, **(C)** midCMV, **(D)** SV40, **(E)** PGK, **(F)** hsp68, and **(G)** minP. Gold points represent significant enhancers or repressors (FDR < 0.1), and gray points represent nonsignificant elements. Circles represent case identified variants, diamonds represent control identified variants and squares represent non-prioritized variants. Vertical dashed lines mark $\log_2 FC = 0.75$ and 1.25, and horizontal dashed lines indicate the significance threshold, FDR = 0.1 ($-\log_{10}(FDR) = 1$). **(H–N)** Corresponding volcano plots for allele x splice status interaction assayed with the same seven promoter backbones. **(H)** CMV, **(I)** SCP1, **(J)** midCMV, **(K)** SV40, **(L)** PGK, **(M)** hsp68, and **(N)** minP

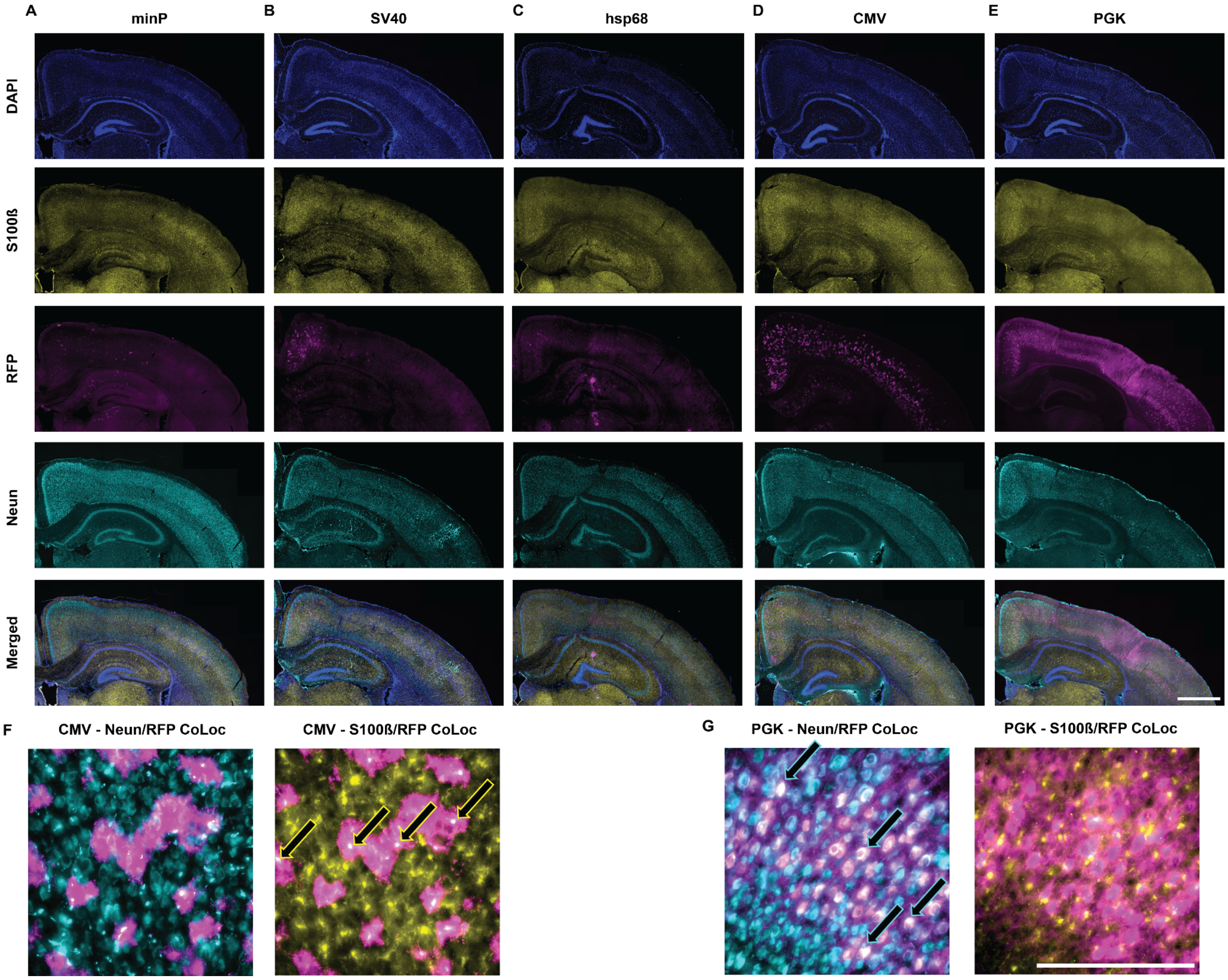


**Figure S9: *In Vivo* IF Expanded Images** Coronal brain sections zoomed in on cortex following AAV delivery of reporter constructs driven by minP **(A)**, SV40 **(B)**, hsp68 **(C)**, CMV **(D)**, or PGK **(E)**. Rows show immunofluorescence for DAPI (nuclei, blue), S100β (astrocytes, yellow), RFP reporter (magenta), and NeuN (neurons, cyan), followed by a merged composite. Scale bar = 1000μm. **F-G)** 40X images of co-localization of RFP ISOMPRA library with neuronal marker (Neun) and astrocytic marker (S100β) for the CMV (F) and PGK (G) promoters. Scale bar = 250μm.

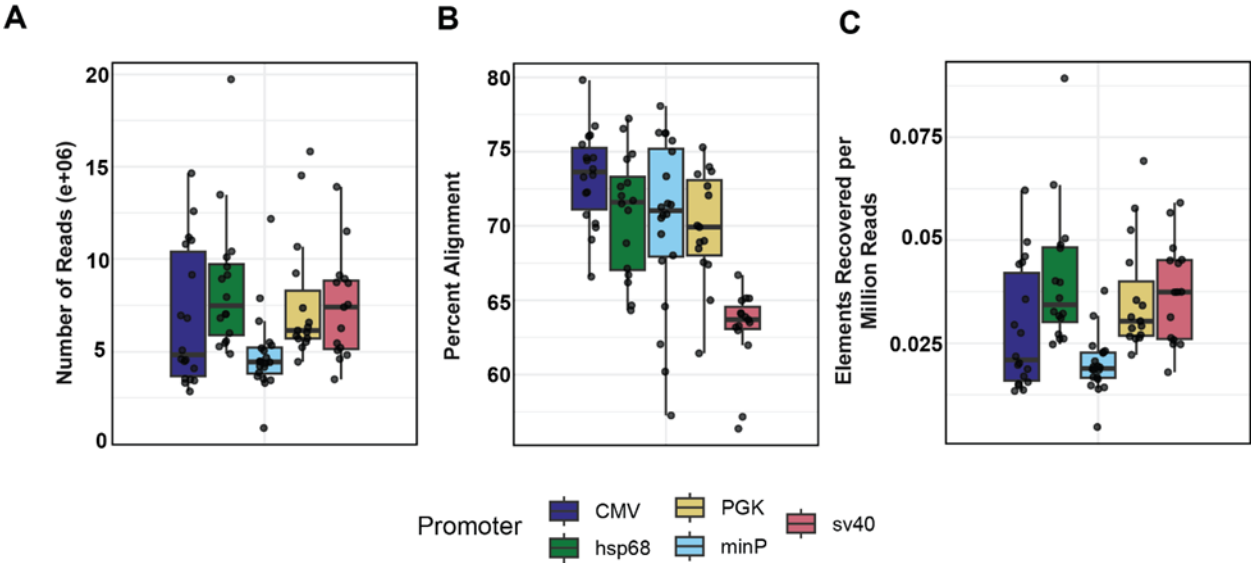



**Figure S10: *In Vivo* QC Graphs (A–C)** Quality control distributions for *in vivo* pre-splice libraries across all five promoters. **(A)** total number of reads obtained per sample; **(B)** alignment rates; **(C)** number of elements recovered per million reads.

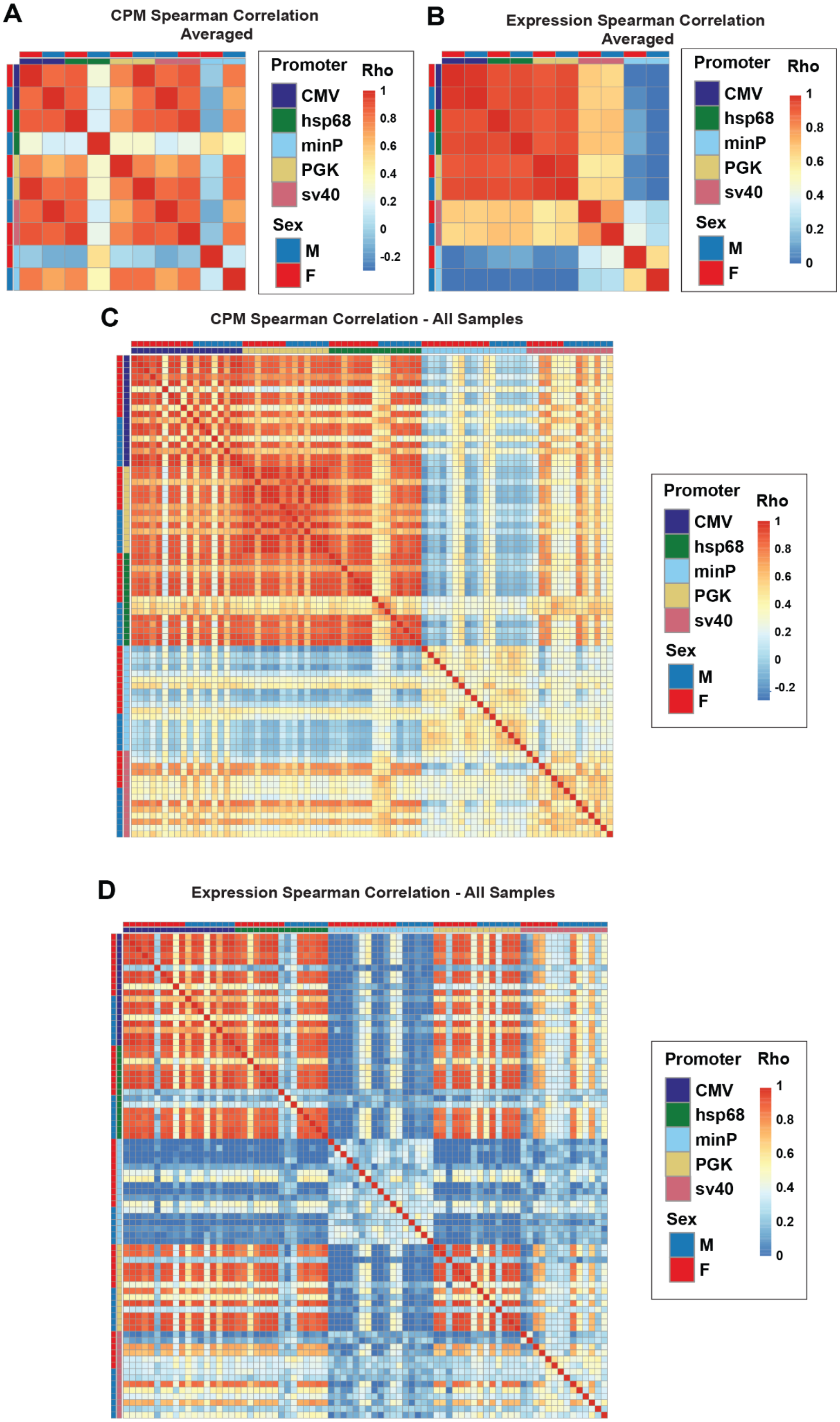


**Figure S11 *In Vivo* Average and Replicate by Replicate Spearman Correlation Heatmap (A-B)** Average CPM **(A)** and Expression (log2RNA/DNA) Spearman correlation **(B)** heatmap across all five promoters. **(C-D)** Sample by sample CPM **(C)** and Expression (log2RNA/DNA) **(D)** Spearman Correlation heatmap across all five promoters.

### Sexes Combined

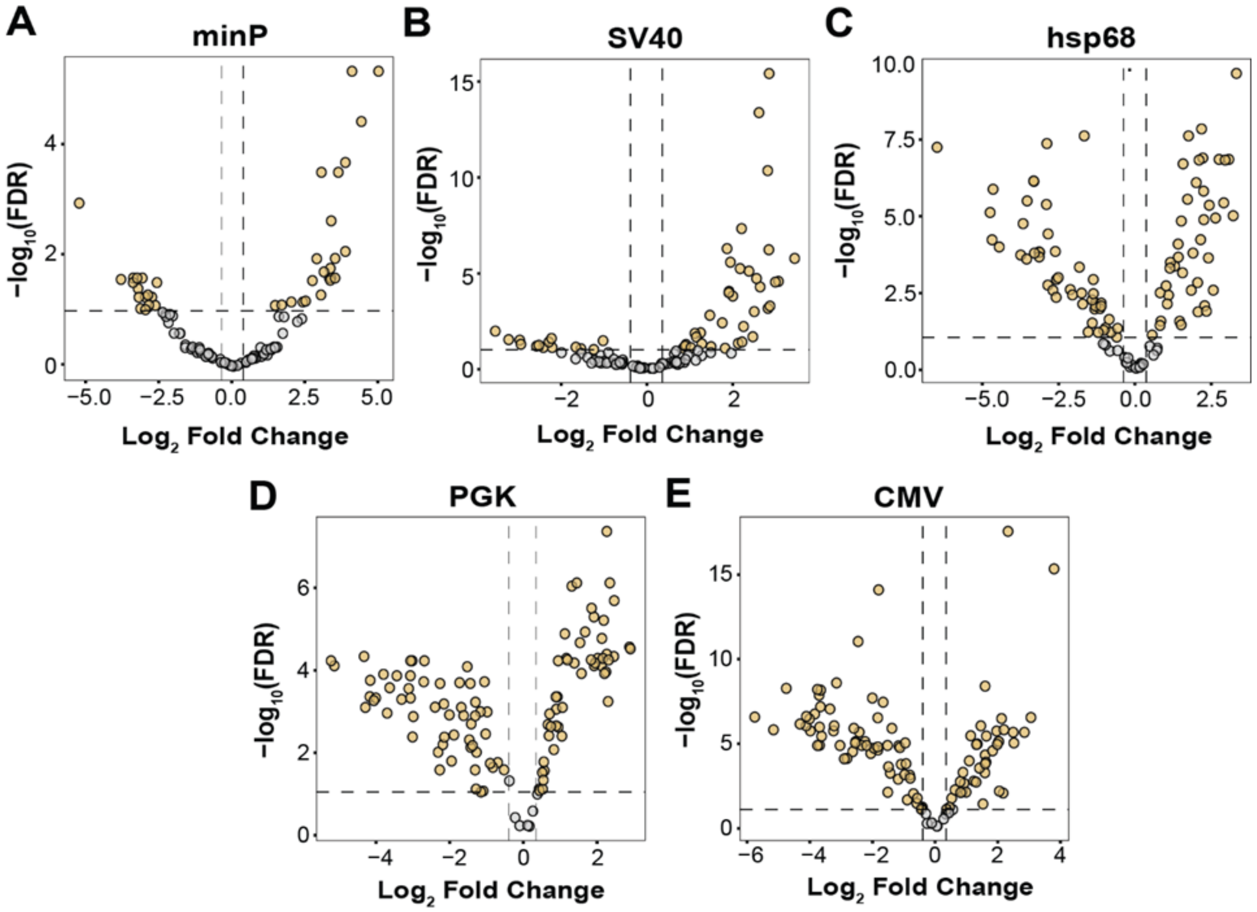


**Figure S12 *In Vivo* Individual Volcano Plots for Enhancer Repressor Identification (A–E)** Pre-splicing volcano plots showing $\log_2$(fold change) versus $-\log_{10}$(FDR) for 101 candidate regulatory elements assayed *in vivo* across the five promoter backbones: **(A)** CMV, **(B)** SV40, **(C)** hsp68, **(D)** PGK, and **(E)** minP. Gold points represent significant enhancers or repressors (FDR < 0.1), and gray points represent nonsignificant elements. Vertical dashed lines mark $\log_2 FC = 0.75$ and 1.25, and horizontal dashed lines indicate the significance threshold, FDR = 0.1 ($-\log_{10}(FDR) = 1$).

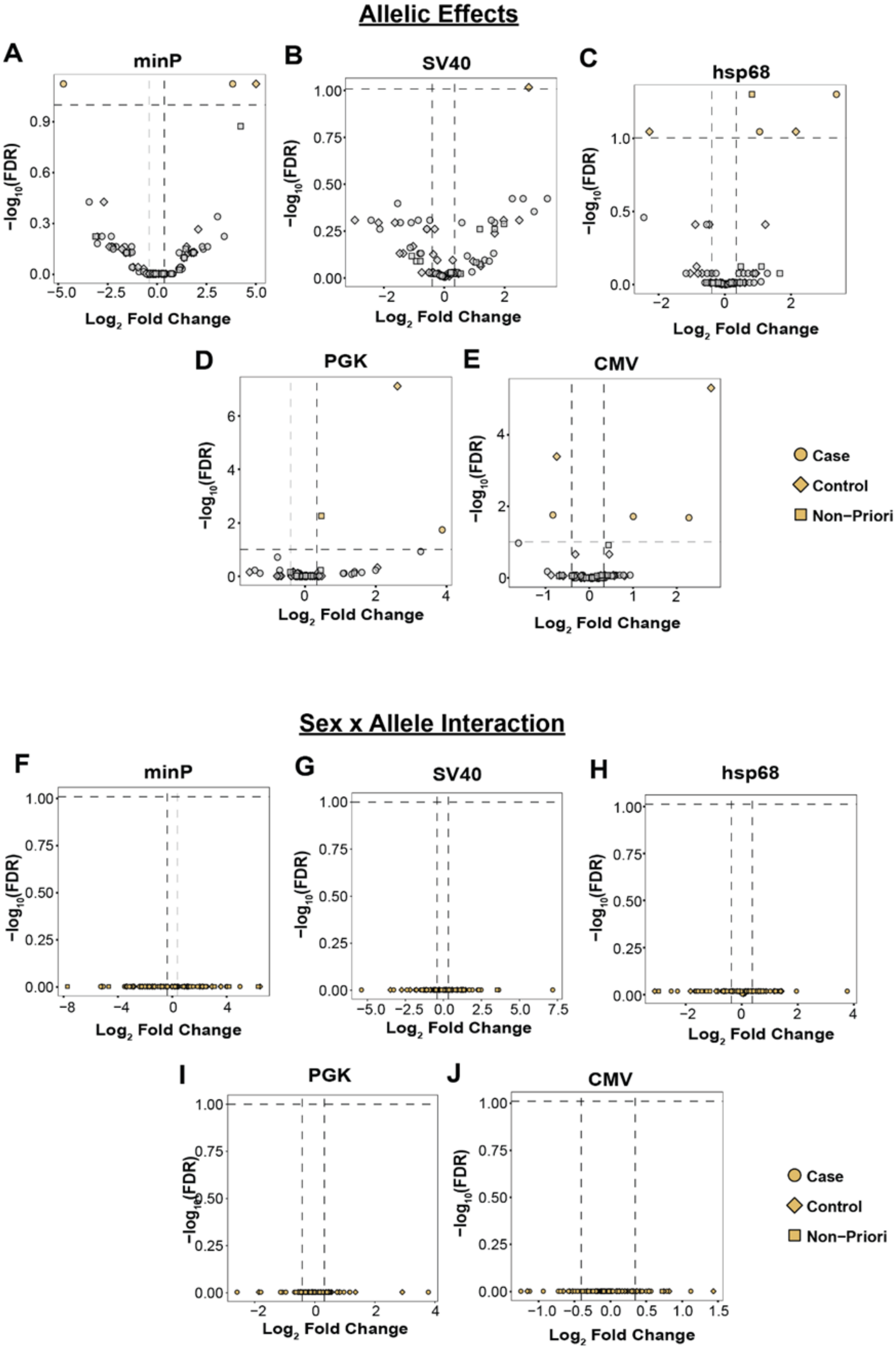


**Figure S13 *In Vivo* Individual Volcano Plots for Allelic Effects and Interaction (A–E)** Allelic volcano plots showing $\log_2$(fold change) versus $-\log_{10}$(FDR) for 101 candidate regulatory elements assayed *in vivo* across the five promoter backbones: **(A)** CMV, **(B)** SV40, **(C)** hsp68, **(D)** PGK, and **(E)** minP. Gold points represent significant enhancers or repressors (FDR < 0.1), and gray points represent nonsignificant elements. Circles represent case identified variants, diamonds represent control identified variants and squares represent non-prioritized variants. Vertical dashed lines mark $\log_2$FC = 0.75 and 1.25, and horizontal dashed lines indicate the significance threshold, FDR = 0.1 (–

$\log_{10}$(FDR) = 1). **(F-J)** Corresponding volcano plots for allele x splice status interaction assayed with the same five promoter backbones. **(F)** CMV, **(G)** SV40, **(H)** hsp68, **(I)** PGK, and **(J)** minP

| Internal Primer Number | Primer Name | Purpose | Sequence |
| --- | --- | --- | --- |
| 2099 | Cre-OFF RT | Reverse Transcription Primer for making libraries from non-Cre-expressing cells (Cre-OFF) | tcgaccctctagtccagatc |
| 2100 | Cre-ON RT | Reverse Transcription Primer for making libraries from Cre-expressing cells (Cre-ON) | gaaatcgtgcgtgaccaatga |
| 2097 | small BC_R (dscDNA Reverse Primer) | Reverse primer for dscDNA PCR step | tatgccgattaacgatgcgg |
| 2015 | Pre-Splicing Forward Primer | Forward primer for dscDNA PCR step to make pre-splicing sequencing libraries | cttgcgtttctgataggcacc |
| 2018 | Post-Splicing Forward Primer | Forward primer for dscDNA PCR step to make post-splicing sequencing libraries | gttcatgcgcttcaaggtgc |
| 1601 | DNA Library Forward Primer | Forward primer for dscDNA PCR step to make plasmid DNA or viral OR splicing agnostic sequencing libraries | gcatggacgagctgtacaag |

**Supplementary Table S1:**Primer list. A list of oligonucleotides specific to this study.
